# Single nucleus RNA sequencing distinguishes early cell types and expression patterns in the fetal cattle horn bud

**DOI:** 10.64898/2026.12.13.773719

**Authors:** Zachary T. Calamari, Owen Kuchinad, Mariya Son, Lila E. Stevens, Gabrielle Becker, Sarem Khilji, Temitayo Olagunju, Danny Schaub, Katie Shira, Morgan Stegemiller, Brenda Murdoch

## Abstract

The genetic mechanisms of horn formation in bovids, the family of even-toed hoofed mammals including cattle, goats, and antelopes, are still unknown. Horns are dangerous to farmworkers and other animals, and they are often removed by physical means that may cause animal welfare concerns, necessitating the development of better genetic controls for preventing horn growth. Much research focuses on postnatal horn formation, rather than the crucial fetal developmental stages when horns initially differentiate from other cranial tissues. We performed single-nucleus RNA sequencing on a fetal cattle horn bud at 70 days post conception to identify cell types and expression patterns of early horn development. We found extensive expression of *RXFP2*, a gene often linked to horn formation, in horn bud nuclei, as well as genes related to bone formation; however, the horn bud at this stage did not tend to express greater-than-average proportions of genes linked to horn formation in previous research. This research provides important context for early stages of horn development through nucleus-level gene expression, allowing greater understanding of how putative horn genes may influence horn formation.

## Introduction

Bovid horns have evolved a great diversity of shapes and sizes, both in the wild and through selective breeding of livestock species. While the evolution of diverse horns may have been important to the animal’s defense and reproductive competition, they can be dangerous to farmers and other animals and contribute to economic losses in meat production (Prayaga 2007; Grandin 2010). Research on horns thus largely focuses on livestock horn development, especially that of cattle (*Bos taurus*). Horn formation begins *in utero* with observable tissue differentiation by 58 days post conception (dpc), such as thickening of the epithelial layers and notable mesenchyme condensation (Wiener et al. 2015; Aldersey et al. 2024). Histological examination of the horn bud at 70 dpc demonstrates continued thickening of the epidermis beyond neighboring frontal skin (Wiener et al. 2015). Despite the great interest in horn development and efforts to understand early tissue development, the underlying genetic mechanisms of horn formation remain unclear. Likewise, although cranial neural crest cells are expected to provide the cells for the horn bud given its location on the frontal bone, this has not been experimentally confirmed, and paraxial mesoderm that patterns the adjacent parietal bone could also provide mesenchymal cells for horn formation (Allais-Bonnet et al. 2013; Y. Wang et al. 2019; Calamari and Flynn 2024).

Previous studies have identified multiple genes and genomic regions potentially linked to horn formation. Candidate genes that appear particularly important for cattle horn formation include *ZEB2*, *RXFP2*, and *IFNGR2* (Capitan et al. 2012; Allais-Bonnet et al. 2013; Glatzer et al. 2013); the effects of mutations in these genes for other bovids like goats and sheep are inconsistent and include epistatic and sex-linked effects not observed in cattle (Dominik et al. 2012; Lühken et al. 2016; Simon et al. 2022; Hu et al. 2026). Genetically hornless (polled) animals are found in most livestock species, and putative mutations responsible for the condition have been identified, yet the exact mechanisms by which these mutations prevent horn growth are unclear (Aldersey et al. 2020, 2023). In cattle, at least four mutations in the *Polled* locus on cattle chromosome one result in polled animals in both sexes, but how they disrupt horn formation has not been discovered (Brenneman et al. 1996; Allais-Bonnet et al. 2013; Aldersey et al. 2020, 2023). Many of these studies focus on identifying genetic polymorphisms in horned and polled animals or measuring expression levels of target genes well beyond the initial fetal patterning of horn tissue development (Medugorac et al. 2012; Allais-Bonnet et al. 2013; Aldersey et al. 2023; Xu et al. 2026; Hao Li et al. 2026), thus they are unable to address what the initial gene signaling is that causes the horn bud to differentiate. Recent efforts to examine gene expression in fetal horn development focused on target-gene approaches rather than broad expression profiling (e.g., Aldersey et al. 2024).

Methods for sequencing gene expression patterns at the cellular level may provide key insights into the cattle horn development process, especially at the earliest stages of fetal development. These methods provide insights into the cell types present in developing tissues as well as potentially unique expression patterns (Ding et al. 2020). The timing and pattern of expression for purported horn-formation genes may have a substantial effect on the developmental process; for example, *RXFP2* expression may be linked to the size and shape of horns, rather than their presence in cattle (Pan et al. 2018; Aldersey et al. 2020, 2024). Cell-level analyses can reveal which cells are present at the earliest stages of horn development, as well as which genes they are expressing as they differentiate, further elucidating the role of those genes in horn formation.

To test the hypothesis that the horn bud is derived from cranial neural crest cells and assess the timing and expression patterns of purported horn-formation genes, we performed single-nucleus RNA sequencing of horn bud and control skin at 70 dpc, when differentiation of the horn bud region is apparent through macroscopic examination (Wiener et al. 2015). Our results showed that, even during these early stages of development, *RXFP2*, *RUNX2*, and multiple putative horn-forming genes are differentially expressed in horn buds at both the level of nuclei and tissue-wide, but horn bud nuclei generally did not express greater proportions of putative horn formation genes than control skin. We demonstrated evidence for the presence of cranial-neural-crest-like cells in the horn bud sample, as well as osteogenic-lineage cells and keratinocytes. These results elucidate the cell populations expressing cranial appendage genes early in development and provide a basis for future functional analyses of the roles of different horn-forming genes in horn growth and development.

## Methods

### Tissue collection and sequencing

A horned Holstein cow was synchronized and artificially inseminated with semen from Holstein bull Einstein 200H11586. The cow was euthanized, and the fetus was collected at 70 days post conception, following University of Idaho Institutional Animal Care and Use Committee protocol IACUC-2022-35. Left and right horn buds were dissected and flash frozen. Skin surrounding each horn bud was collected separately and flash frozen to serve as a control (Fig. 1). Samples were sent to a third-party sequencing service for nuclei extraction and sequencing. Nuclei were dissociated using Miltenyi Nuclei Extraction buffer in the gentleMACs dissociation system following manufacturer protocol (Miltenyi Biotec, CA, USA), then counted using Acridine orange/propidium iodide dye with a high-throughput cell counter. Extracted nuclei were sequenced following the 10X Genomics Chromium 3’ gene expression protocol (10X Genomics, CA, USA). Following sequencing, reads were aligned to the *Bos taurus* ARS-UCD2.0 genome assembly (Ensembl release 114) and quantified using CellRanger v8.0.1.

**Figure 1:**
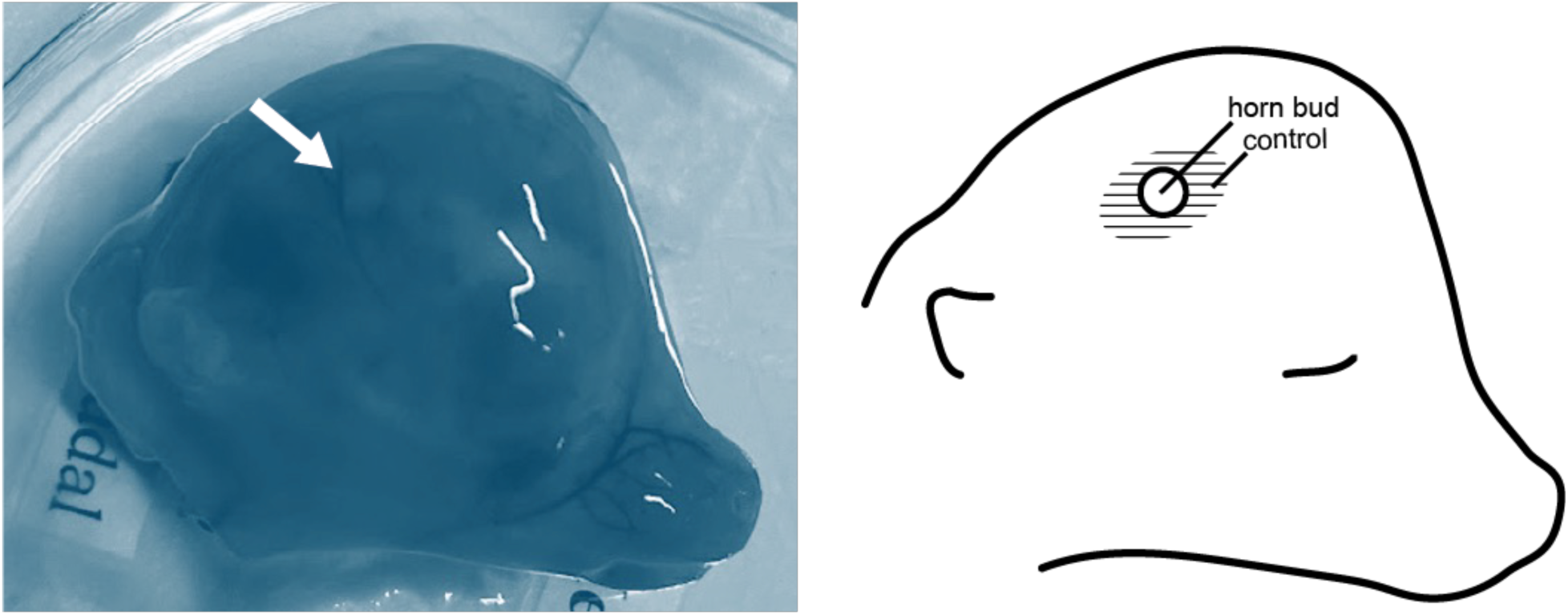
False color image and illustration of the horn bud and sampling region in 70 days post conception fetal cattle. White arrow indicates the location dissected as the horn bud sample. Control tissue was collected from the approximate area surrounding the horn bud, as illustrated on the right.

### Quality control and data normalization

Quality control and single-nucleus RNA-seq analysis were performed using Seurat v5.3.1 in R v4.5.1. We performed comprehensive quality control filtering on raw data to remove low-quality nuclei. Mitochondrial gene counts were identified by subsetting genes named with the “MT-” prefix as well as two mitochondrial genes without this prefix in the annotation, ND1 and ND5. Although these may be mitochondrial genes inserted into the nuclear genome (Grau et al. 2020), we opted to include them as mitochondrial genes to avoid potential misalignment with true mitochondrial reads. We calculated for each nuclei the total Unique Molecular Identifier (nUMI) counts per nucleus, number of detected genes per nucleus (nGene), and log-transformed gene complexity measured by genes per UMI (log10GenesPerUMI). After examining violin and kernel density plots, we retained only high-quality nuclei, those with nUMI ≥ 500, nGene ≥ 350, and log10GenesPerUMI > 0.85.

We assessed mitochondrial gene proportion for reads from each nucleus using the *PercentageFeatureSet* function, observing a low median mitochondrial gene proportion of 0.0006355, appropriate for single nucleus RNA sequencing data. To establish a conservative filtering threshold for nuclei with higher mitochondrial gene counts, we employed a robust statistical approach using the Median Absolute Deviation (MAD). We calculated an outlier threshold for mitochondrial gene proportion as the median plus 3×MAD (0.002957646). However, to ensure adequate filtering in this low-mitochondrial context, we applied a minimum threshold of median plus 0.5% (0.005635526), using the higher of these two values as our final cutoff (Amezquita *et al*., 2020). This approach flagged 1451 cells (9.7% of total) for removal; these nuclei were approximately evenly distributed in the horn bud and control skin samples (10.8% of horn bud and 8.7% of control skin nuclei removed).

After all QC measures of the 14,901 nuclei, a total of 1,485 nuclei were removed, leaving 6,413 nuclei from the horn bud sample and 7,003 nuclei from the surrounding skin sample as a control (13,416 nuclei total). We also filtered genes expressed in fewer than 10 nuclei. The final gene list contained 21,937 genes from the original set of 34,209.

To address variation in sequencing depth per nucleus and differences in gene abundance and gene variance, we performed normalization and variance stabilization on the 3,000 most variable genes using SCTransform v0.4.1 (Choudhary and Satija 2022). Covariates including nUMI, nGene, mitochondrial content, and cell cycle phase did not significantly drive principal component variation, so we did not apply a regression for these variables during SCTransform. We then integrated the horn bud and skin data using the reciprocal PCA workflow in Seurat to align shared biological states while accounting for sample-specific technical variation. Integration anchors were identified using the top 3,000 highly variable genes selected during SCTransform normalization.

### Nuclei clustering, cell type identification, and cluster comparisons

Following integration of the horn bud and skin data, we determined the optimal number of principal components (PCs) for downstream clustering analysis. Based on the inflection point where standard deviation explained by each PC diminished, we retained 32 PCs for downstream analyses. An adaptive k-nearest neighbor algorithm determined the best value for *k* to produce the k-nearest neighbor graph of nuclei and subsequent clusters capturing the variation in our data (J. Li et al. 2024). We explored a wide range of clustering resolutions and determined the optimal clustering resolution was 0.45, as this setting avoided both over splitting clusters (higher resolution) and merging distinct clusters (lower resolutions).

We used multiple approaches to identify cell types for each nucleus cluster. We performed automated, reference-based nucleus mapping to a human fetal reference database (J. Cao et al. 2020) using default settings in Azimuth (Hao et al. 2021). We also identified overexpressed (positive average log_2_ fold change) marker genes for each nucleus cluster using Seurat’s *FindAllMarkers* function with p-value threshold of 0.001. In each cluster, we extracted the top 25 marker genes with different minimum prevalence percentages: genes found in at least 10% of the nuclei or at least 33% of the nuclei. These marker genes were the basis for manually assigned cell type identities based on published cell marker profiles.

For functional annotation of cluster-specific marker genes and additional exploration of cluster cell type identity, we performed gene ontology (GO) enrichment analysis using the clusterProfiler R package (Yu et al. 2012). For each cluster, marker genes were filtered to retain only those with strong differential expression (adjusted p-value < 0.01 and average log_2_ fold change > 4). If a cluster didn’t have at least 50 genes with the threshold average log_2_ fold change, the top 50 marker genes were used regardless of the average log-fold change. Cattle gene symbols were converted to ENTREZ gene identifiers with the org.Bt.eg.db annotation database (Carlson 2025) to ensure species-appropriate gene mapping. We then identified enriched biological process GO terms using the *enrichGO* function in clusterProfiler. We applied a Benjamini-Hochberg correction for multiple testing to p-values and considered GO terms enriched when adjusted p-value was less than 0.05 and q-value was less than 0.2. This approach identified many GO terms with similar or overlapping functions, thus we simplified the lists of GO terms, collapsing those with at least 2/3 semantic similarity based on the Wang et al. (2007) metric implemented in clusterProfiler.

To further distinguish cell clusters and support cluster identifications, we computed a cell-cell signaling network between all clusters using CellChat v2. Gene expression counts were subset to the genes in the CellChat human secreted signaling database. A Wilcoxon rank sum test identified the highly variable ligand-receptor pairs with a Bonferroni-corrected p-value threshold of 0.05 (Jin et al. 2021, 2025). We then estimated cell-cell communication networks at both the level of specific ligand-receptor pairs (e.g., FGF2-FGFR1) and their consolidated pathways (e.g., FGF) using CellChat’s default “trimean” method to calculate mean gene expression per cluster. We filtered the resulting networks to exclude those with fewer than 10 nuclei present.

### Differential gene expression

We conducted differential gene expression (DE) analyses to identify genes that were significantly over- or underexpressed in horn bud versus skin samples. Three complementary approaches were implemented: (1) global, tissue-wide DE between all horn bud and all control skin nuclei, (2) cluster-specific DE between nuclei within each cluster and all other nuclei, and (3) within-cluster DE to identify cell-type-specific transcriptional differences between horn bud and control skin. For the tissue-wide and within-cluster DE analysis, we subset the integrated dataset by sample identity or sample and cluster identity and then used the *FindMarkers* function to compare nuclei from horn tissue against those from skin. We employed a Wilcoxon rank sum test to analyze differential expression, filtering genes expressed by fewer than 10% of nuclei between and within clusters or 33% of tissue-wide nuclei. Genes with a Bonferroni adjusted p-value below 0.01 and average log_2_ fold change above 1.5 were considered significantly differentially expressed.

## Results

Our adaptive k-nearest neighbor clustering of nuclei identified 23 clusters (Fig. 2). We based initial cluster identifications on reference mapping using Azimuth. Manual review of gene expression (Table S1), gene ontology enrichment (Table S2), and the cell-cell signaling network analysis further refined our assessments of cluster identities. Eleven clusters were identified as mesenchymal (stromal) cells. Four clusters expressed genes that marked them as part of an osteogenic lineage (e.g., pre-osteoblasts, osteoblasts, osteoclasts), and one cluster expressed clear nervous tissue markers. We identified a cluster of potential keratinocytes that overexpressed multiple keratin-related genes (*KRT1*, *KRT4*, *KRT5*, *KRT10*, *KRT14*, *KRT15*, *KRT17*, *KRTDAP*, *TP63*, *CDH1*, and *CDH13*) and had significant enrichment for the gene ontology term “keratinocyte differentiation” (GO:0030216). Horn bud nuclei in this cluster significantly overexpressed the keratin genes *KRT14* and *KRT6B* relative to control skin nuclei. Additional clusters include lymphoid cells, lymphatic endothelial cells, vascular endothelial cells, and satellite cells. We found 25 significantly enriched cell-cell signaling pathways across all clusters (Fig. 3).

**Figure 2:**
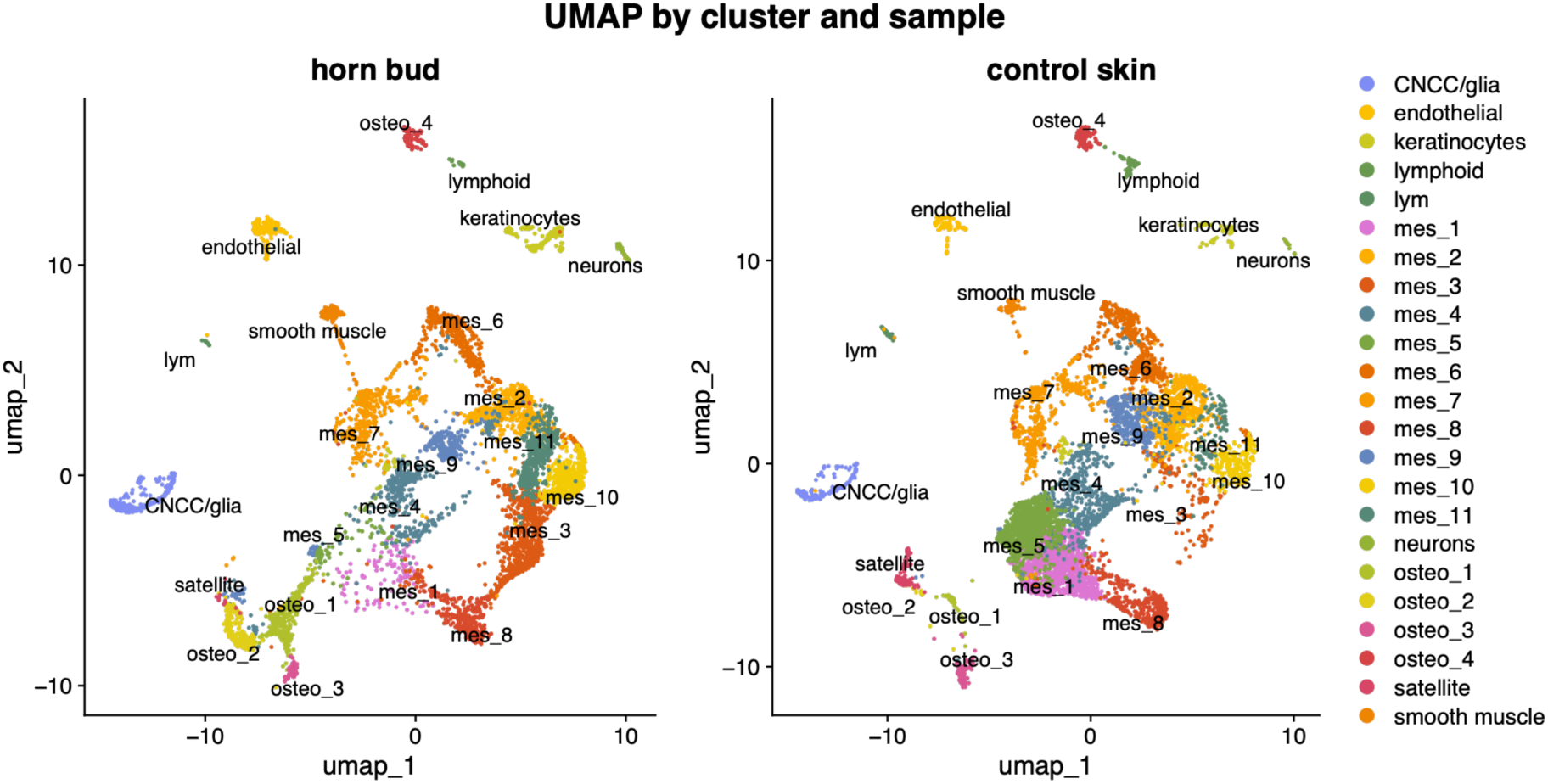
Uniform manifold approximation and projection (UMAP) of horn bud and control skin nuclei. Each point represents a single nucleus. Nuclei are colored by cluster membership, determined by an adaptive K-nearest neighbor clustering algorithm. Putative cell type identifications for each cluster are based on reference-guided Azimuth, differential expression, gene ontology, and cell-cell signaling results. Abbreviations: CNCC = cranial neural crest cells, endothelial = vascular endothelium, lym = lymphatic endothelium, mes = mesenchymal, osteo = osteogenic.

**Figure 3:**
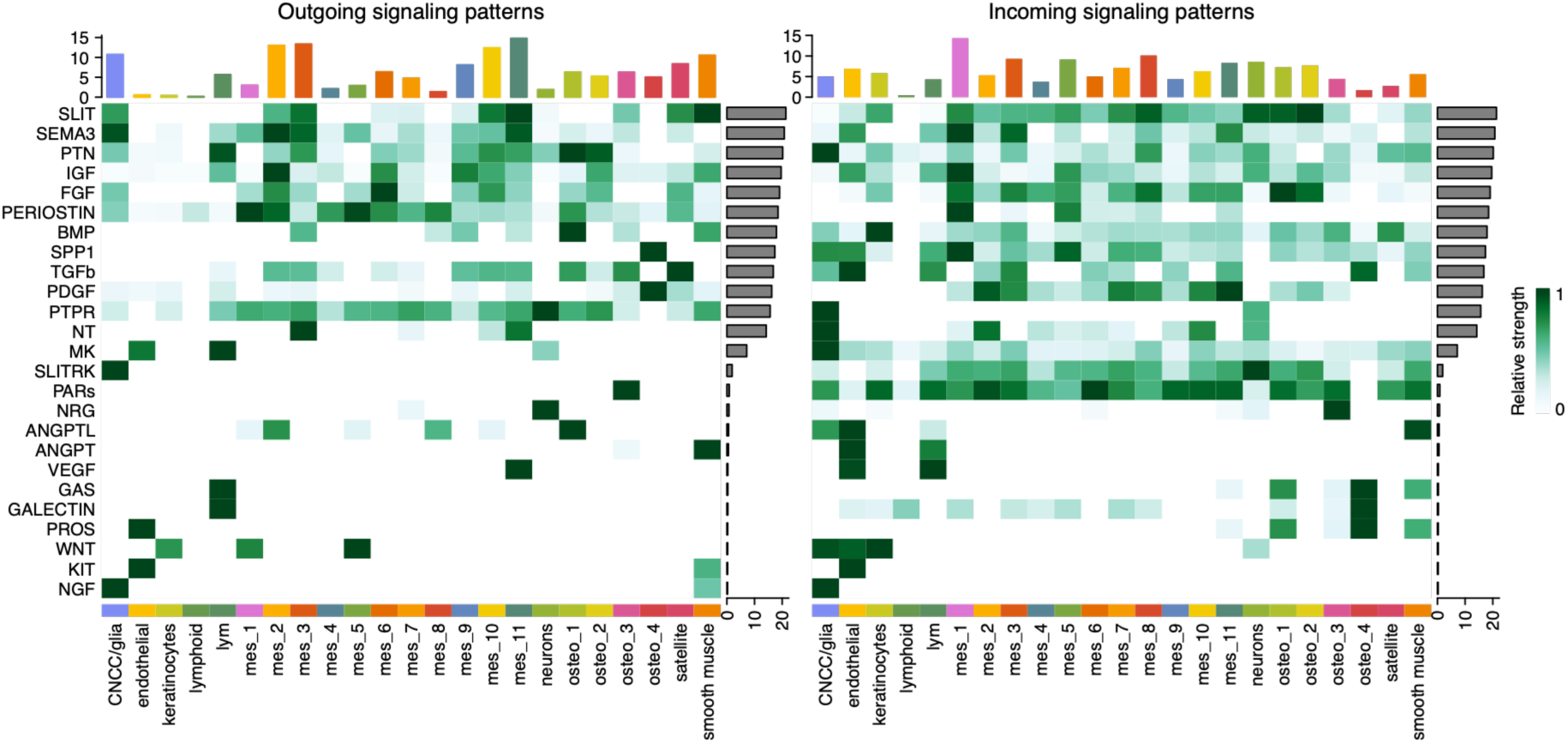
Heatmaps of outgoing and incoming cell-cell signaling between clusters. Rows are significant signaling pathways, columns are nuclei clusters. Histograms at the top of each plot represent the number of signaling pathways that were significant for each cluster; histograms on the right of each plot represent the number of nuclei clusters for which that pathway was significant. Heatmap color scale is the probability of intracellular communication. Abbreviations: CNCC = cranial neural crest cells, endothelial = vascular endothelium, lym = lymphatic endothelium, mes = mesenchymal, osteo = osteogenic.

Both tissues (horn bud and control skin) were represented in all clusters (Fig. 4). Ten clusters had high proportions of horn bud nuclei, including five that were at least 75% horn bud nuclei. Several clusters identified as the same cell type differed in the contributions of horn bud and control skin nuclei. Mesenchymal clusters 1 and 5 mainly contained control skin nuclei, while mesenchymal clusters 3, 10, and 11 mainly had horn bud nuclei. Osteogenic clusters 1 and 2 had high proportions of horn bud nuclei. Osteogenic clusters 3 and 4 were more closely split between both samples but had slightly higher proportions of control skin nuclei. The CNCC/glia, satellite, and neuron clusters all expressed some nervous-tissue signals; two of these, the CNCC/glia and neuron clusters, contained high proportions of horn bud nuclei, while the satellite cell cluster had a high proportion of control skin nuclei.

**Figure 4:**
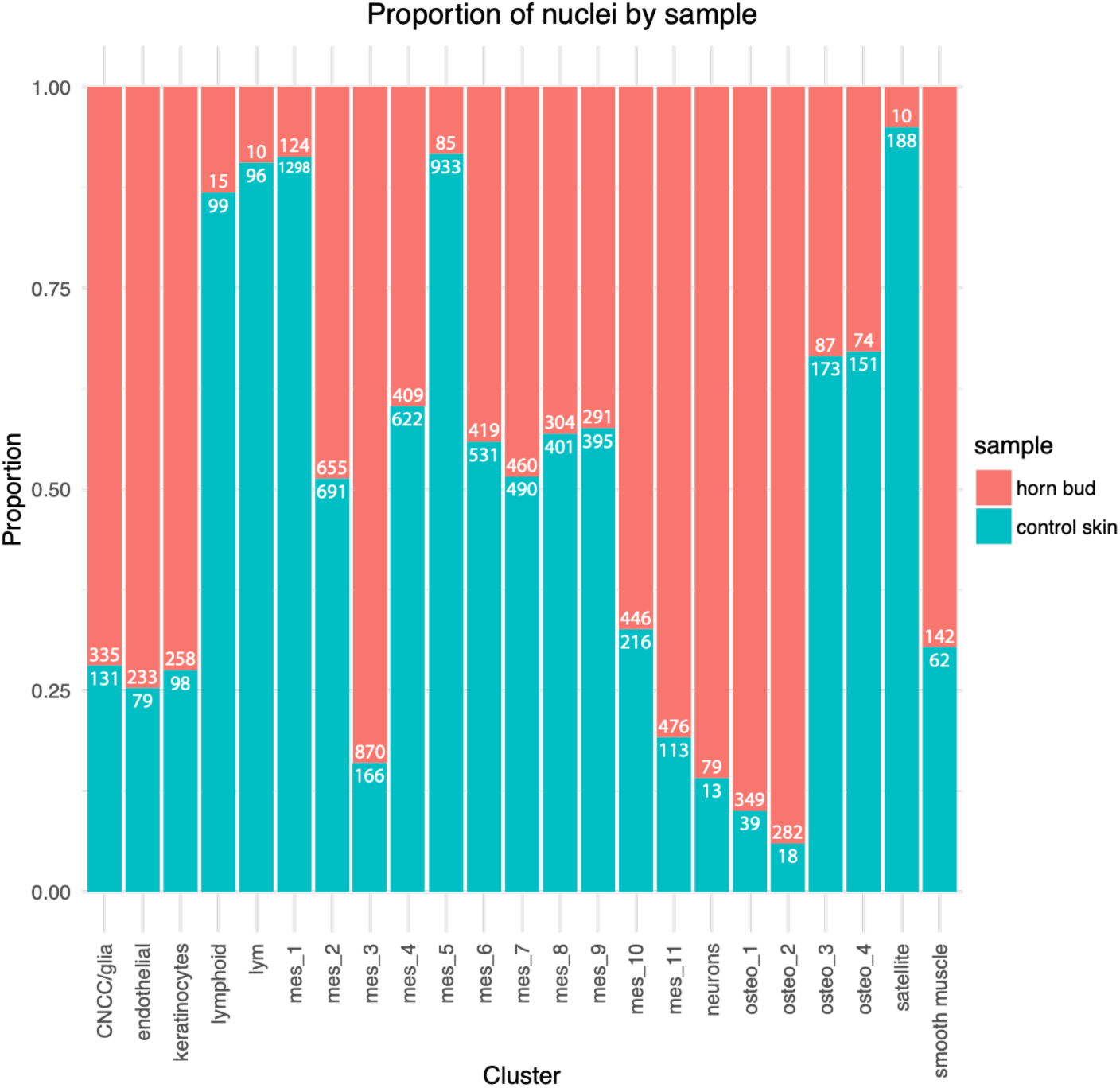
Plot of proportions of nuclei from each tissue (horn bud or control skin) in each cluster. Proportions demonstrate different cell compositions of the horn bud and control skin, with 10 clusters predominantly composed of horn bud nuclei (mesenchymal cells 3, 10, and 11; CNCC/glia, osteogenic cells 1 and 2, keratinocytes, vascular endothelial cells, smooth muscle, and neurons) and seven clusters predominantly composed of control skin nuclei (mesenchymal cells 1 and 5, osteogenic cells 3 and 4, satellite cells, lymphoid, and lymphatic endothelial cells). White numbers represent horn bud or control skin nuclei counts in each cluster. Abbreviations: CNCC = cranial neural crest cells, endothelial = vascular endothelium, lym = lymphatic endothelium, mes = mesenchymal, osteo = osteogenic.

### Mesenchymal-like cells

The nuclei in 11 clusters expressed gene markers, GO enrichment, and secreted cell signaling pathways that support their identification as mesenchymal cells. The three clusters with a high proportion of nuclei from the fetal horn bud, mesenchymal clusters 3, 10, and 11, all significantly overexpress *RXFP2* compared to all other cell clusters. Horn bud nuclei overexpressed *RXFP2* relative to control skin nuclei in mesenchymal clusters 1, 2, 4, 6, 7, 8, and 9, but not in mesenchymal clusters 3, 10, and 11 (Fig. 5, Table S3). Mesenchymal condensations are apparent in developing horns by 58 days (Aldersey et al. 2024); our differential gene expression analyses found significant overexpression of the cell adhesion gene *NCAM2* in mesenchymal cluster 2 compared to all other clusters, and *RUNX2*, required for mesenchymal condensation and subsequent osteoblast differentiation (Qin et al. 2019), was significantly overexpressed in horn bud nuclei in 13 clusters (Fig. 6). These nuclei clusters also were active in broadly expressed cell-cell signaling pathways, with some of the strongest signals in the SLIT, SEMA3, PTN, IGF, FGF, POSTN, and PTPR pathways originating in these clusters. The major incoming signals for these nuclei were from the SLIT, FGF, PDGF, and SLITRK pathways. Both the BMP and TGFb pathways were active in these nuclei. BMP signaling involved ligand expression in four mesenchymal clusters and receptor expression in most other clusters except the potential lymphoid cells, while TGFb ligands and receptors were more limited in their distribution (Fig. 7, S1-S23). Analysis of these pathways include multiple ligand-receptor pairs; however, certain ligand-receptor pairs were more common in our analysis, including SEMA3A-NRP1, SPP1-CD44, and POSTN-ITGAV-ITGB3/ITGB5.

**Figure 5:**
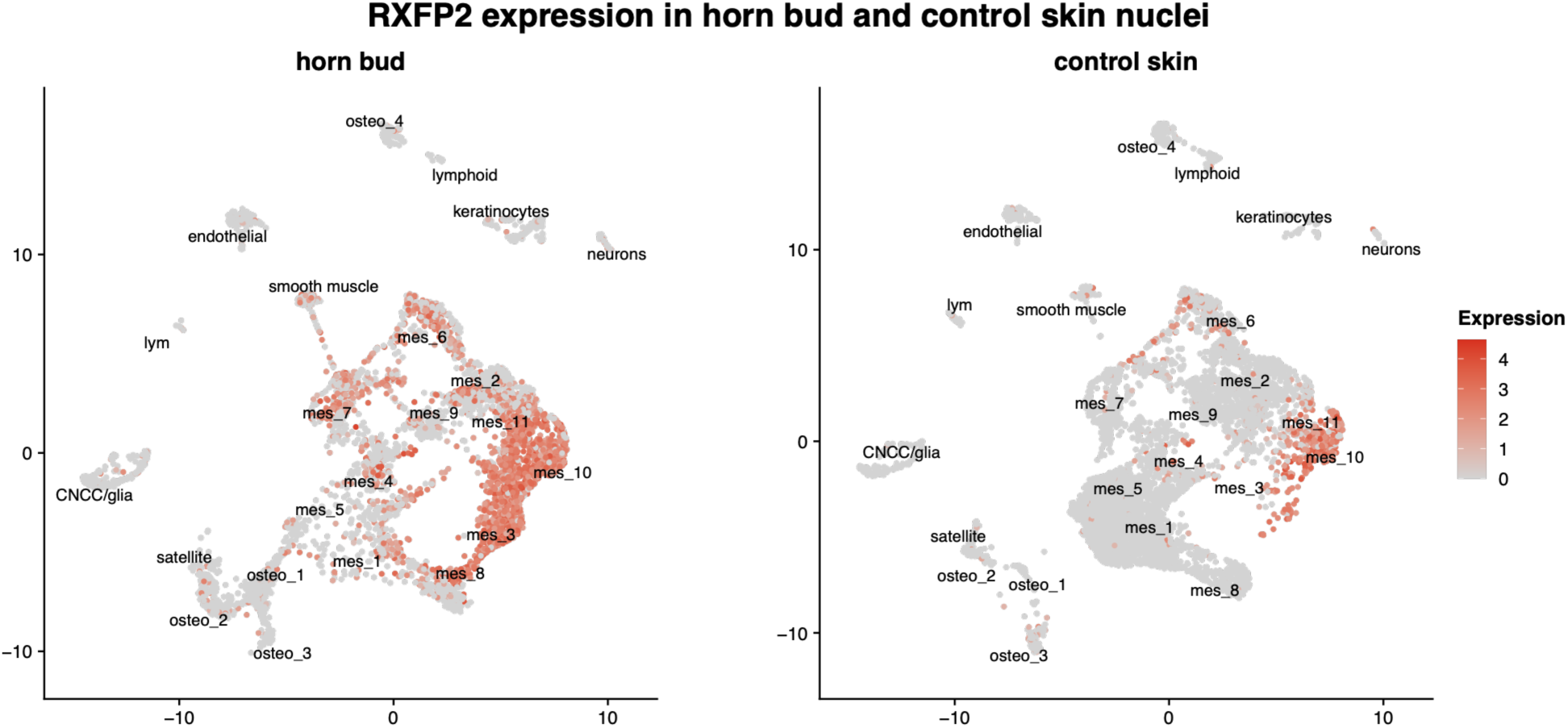
Heatmap showing log-normalized expression of *RXFP2* in horn bud and control skin nuclei. *RXFP2* was broadly expressed in multiple mesenchymal clusters of horn bud nuclei. It was significantly differentially expressed by mesenchymal cell clusters 3, 10, and 11 relative to all other clusters. Abbreviations: CNCC = cranial neural crest cells, endothelial = vascular endothelium, lym = lymphatic endothelium, mes = mesenchymal, osteo = osteogenic.

**Figure 6:**
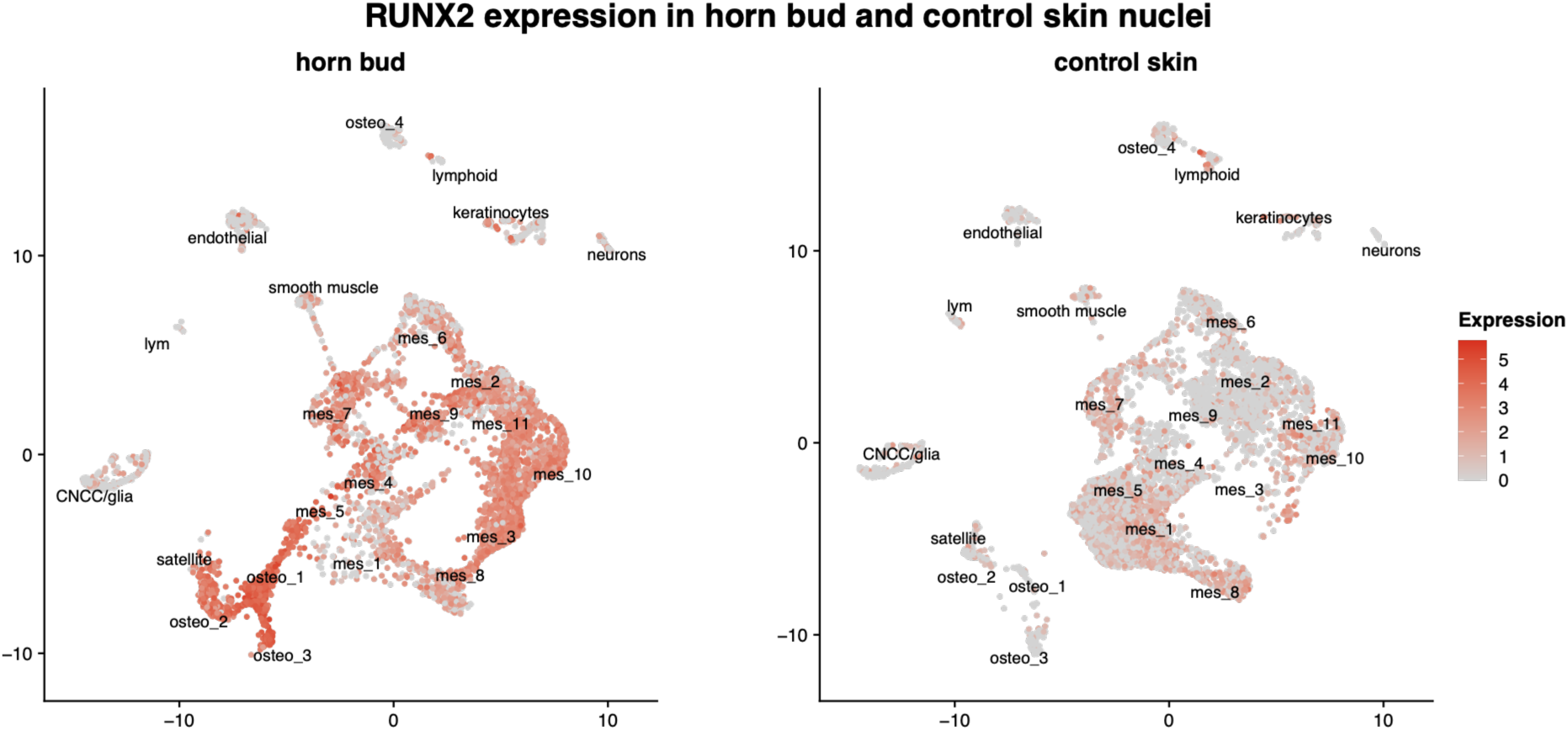
*RUNX2* expression in horn bud and control skin nuclei, colored by log scaled expression values. Expression significantly differed within and between clusters and between the horn bud tissue and control skin tissue. *RUNX2* expression overall was higher in the horn bud nuclei. Abbreviations: CNCC = cranial neural crest cells, endothelial = vascular endothelial, lym = lymphatic endothelium, mes = mesenchymal, osteo = osteogenic.

**Figure 7:**
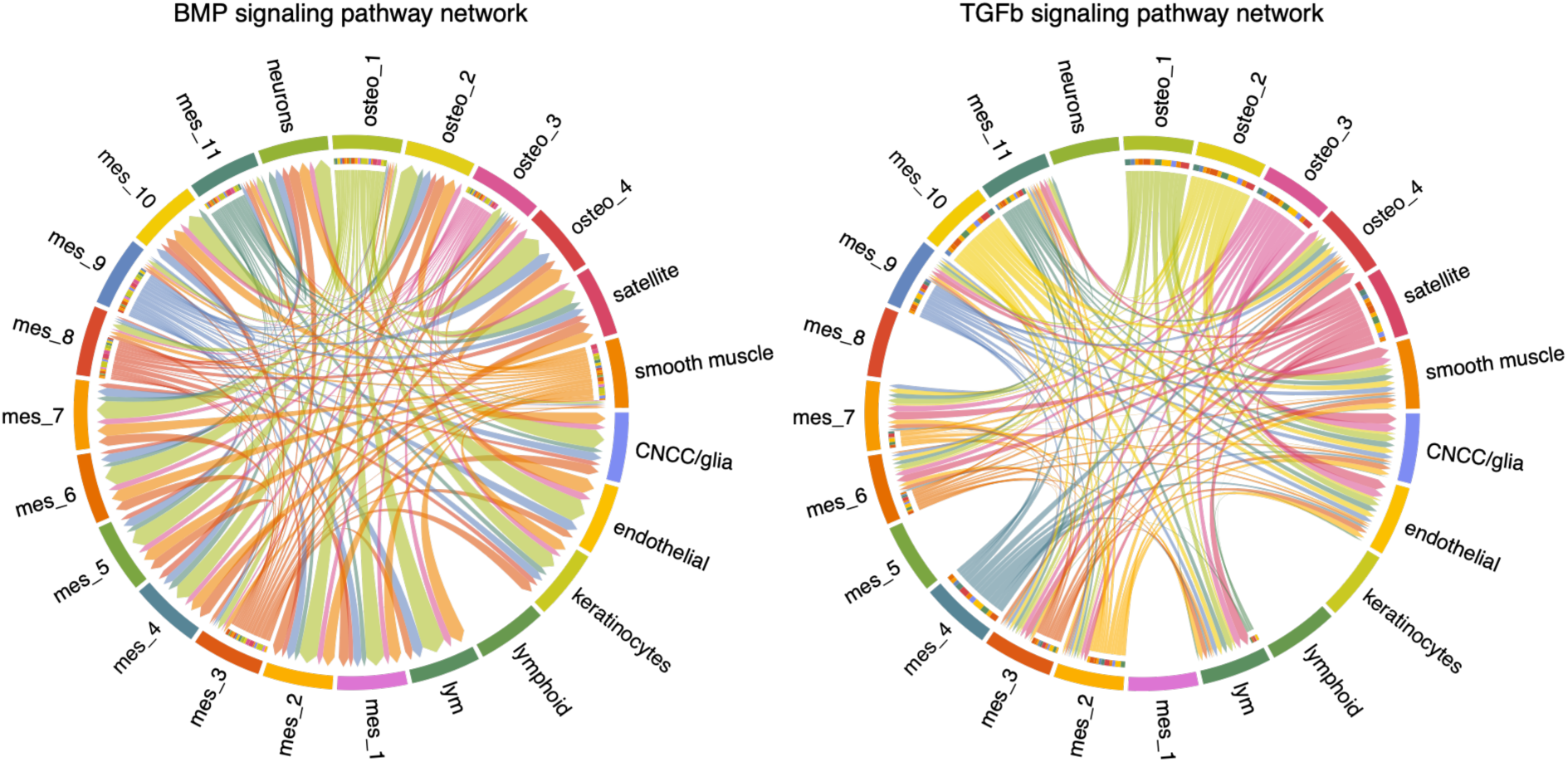
Network diagrams showing ligand-receptor expression in the BMP and TGFb signaling pathways. Ligands expressed by a cluster are marked with boxes colored by the corresponding target cluster. Receptors expression is denoted with pointed lines in the color of the source ligand. Abbreviations: CNCC = cranial neural crest cells, endothelial = vascular endothelial, lym = lymphatic endothelium, mes = mesenchymal, osteo = osteogenic.

### Cranial neural crest-like cells

One cluster expressed canonical neural crest cell markers, including high expression of *SOX10* (average log fold change of 8.59 across 47% of nuclei in the cluster) and *PAX3* (average log fold change of 6.40, expressed in 35.8% of nuclei). Gene ontology enrichment analysis showed significant enrichment of three neural-crest related pathways (“neural crest cell development” (GO:0014032), “neural crest cell differentiation” (GO:0014033), and “neural crest cell migration” (GO:0001755)). Nuclei in this cluster also share some gene expression patterns found in glia, including overexpression of *NGFR* without significant expression of *NES* (He et al. 2021; Chan et al. 2021). Cell-cell signaling results also demonstrated enrichment of neuron-related signaling pathways, including both ligands and receptors in the NGF signaling pathway and increased expression of PTN, NT, and MK pathway receptors (Fig. 3). Only a single gene, *NRN1*, was significantly overexpressed, and 14 genes were underexpressed in the within-cluster horn bud vs control skin nuclei comparison.

### Osteogenic-lineage nuclei

Four nuclei clusters demonstrated gene expression patterns typical of osteoblasts, osteoclasts, or mesenchymal cells in a state of differentiation toward these cell types. Osteogenic clusters 1 and 2 contained a high proportion (at least 90%) of horn bud nuclei; the other two clusters had only around 40% horn bud nuclei. The clusters with high proportions of horn bud nuclei significantly overexpressed multiple genes for osteoblast differentiation and bone development, including *RUNX2* (osteogenic cluster 1), *SP7*, and *DLX5*, although fewer than 33% of nuclei expressed *SP7* and *DLX5*. Osteogenic cluster 2 overexpressed *LMX1B*, a gene linked to coronal suture mesenchyme and multiple genes associated with stromal cells from bone marrow (Hay et al. 2018). We identified osteogenic cluster 4 as potential osteoclasts based on expression of *SPP1*, *CD14*, *ACP5*, and *TNFRSF11A*. Bone-formation related signaling pathway ligands *SPP1* and *PDGFB* were expressed nearly exclusively by osteogenic cluster 4 (the cluster of nuclei likely from vascular endothelial cells also expressed *PDGFB*), further supporting osteoclast or pre-osteoclast identity for these nuclei. Numbers of DE genes between horn bud nuclei and control skin nuclei in these clusters ranged from a minimum of 5 genes in osteogenic cluster 4, one of the lowest across all clusters, to a maximum of 1,006 genes in osteogenic cluster 3, the highest across clusters.

### Tissue-wide analysis

We also assessed tissue-wide gene expression patterns, comparing the horn bud to control skin across all nuclei. This tissue-wide analysis identified 9 genes that were significantly differentially expressed in over 50% of horn bud nuclei (all of which were expressed in fewer than 40% of control skin nuclei; Table 1, full results in Table S4). Genes significantly differentially expressed in lower percentages of horn bud nuclei include key horn development and bone-related genes such as *ALX1* and *RXFP2* (approximately 40% of nuclei).

**Table 1:**
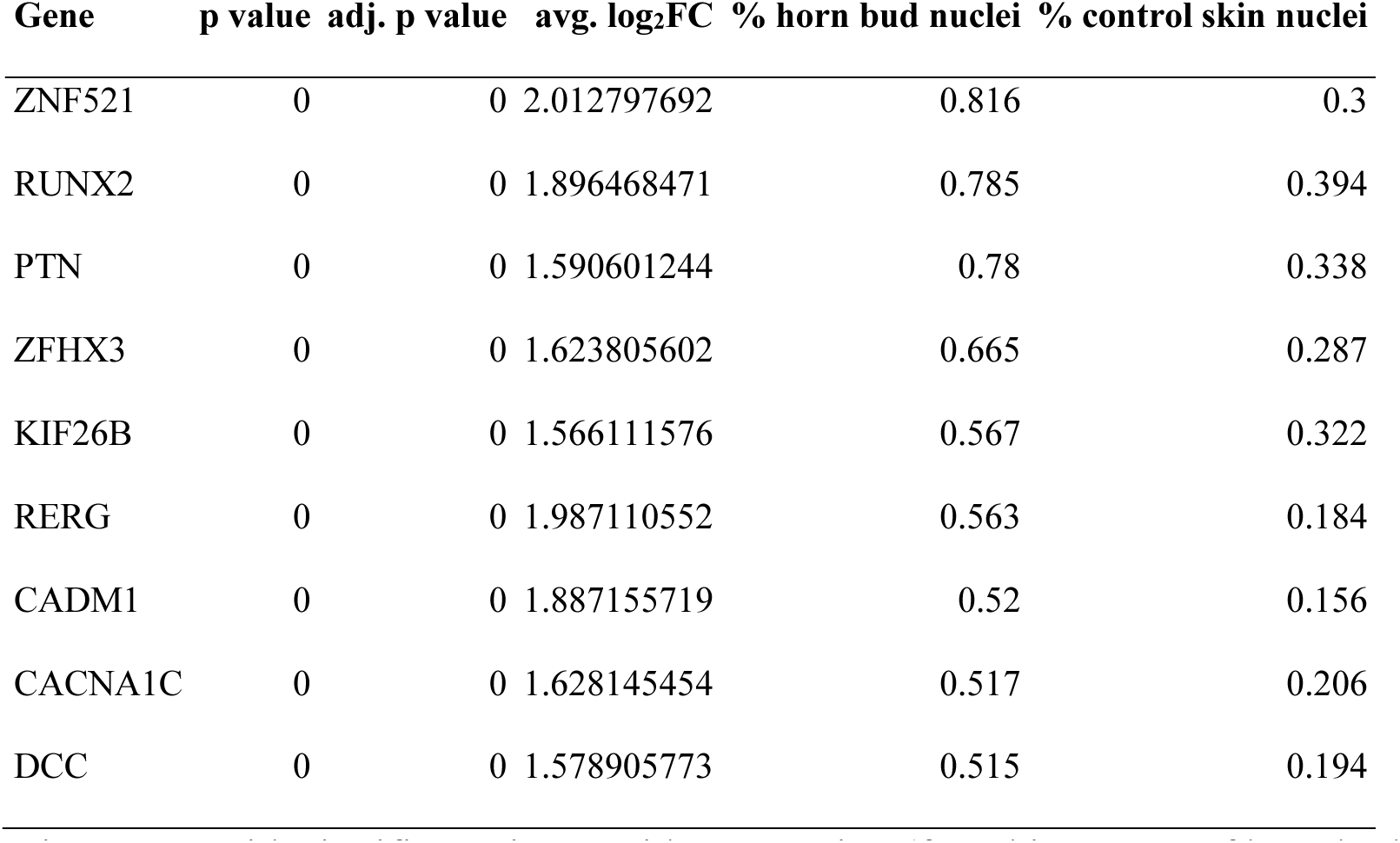
Nine genes with significant tissue-wide expression (found in ≥ 50% of horn bud nuclei).

| **Gene** | **p value** | **adj. p value** | **avg. log<sub>2</sub>FC** | **% horn bud nuclei** | **% control skin nuclei** |
|---|---|---|---|---|---|
| ZNF521 | 0 | 0 | 2.012797692 | 0.816 | 0.3 |
| RUNX2 | 0 | 0 | 1.896468471 | 0.785 | 0.394 |
| PTN | 0 | 0 | 1.590601244 | 0.78 | 0.338 |
| ZFHX3 | 0 | 0 | 1.623805602 | 0.665 | 0.287 |
| KIF26B | 0 | 0 | 1.566111576 | 0.567 | 0.322 |
| RERG | 0 | 0 | 1.987110552 | 0.563 | 0.184 |
| CADM1 | 0 | 0 | 1.887155719 | 0.52 | 0.156 |
| CACNA1C | 0 | 0 | 1.628145454 | 0.517 | 0.206 |
| DCC | 0 | 0 | 1.578905773 | 0.515 | 0.194 |

[illegible]

### Putative horn genes

Across all three comparisons, we found significant differential expression of 2,136 out of 7,067 genes with putative links to horn formation (Table S5). On average, 36% of the genes differentially expressed by each cluster have been linked to horn formation (Table 2). Six of the 10 clusters with greater than 50% horn bud nuclei (Fig. 4) had higher-than-average proportions of DE putative horn formation genes relative to other clusters. Comparing horn bud to control skin nuclei within each cluster, on average 40% of DE genes were from the putative horn formation gene list. Although five clusters with a high proportion of horn bud nuclei expressed higher than average proportions of putative horn genes, these clusters often had few differentially expressed genes overall. When horn bud nuclei differentially expressed approximately 100 or more genes within a cluster, the proportion of putative horn genes was closer to the 40% average. In the between cluster DE analysis, above average proportions of putative horn genes were found in the keratinocyte, osteogenic, lymphoid, vascular endothelial, satellite, smooth muscle, and two mesenchymal cell clusters. In the within cluster DE analysis, horn bud nuclei overexpressed higher than average proportions of putative horn genes in the neuron, smooth muscle, vascular endothelial, keratinocyte, satellite, CNCC/glia, three mesenchymal cell, and third osteogenic clusters.

**Table 2:**
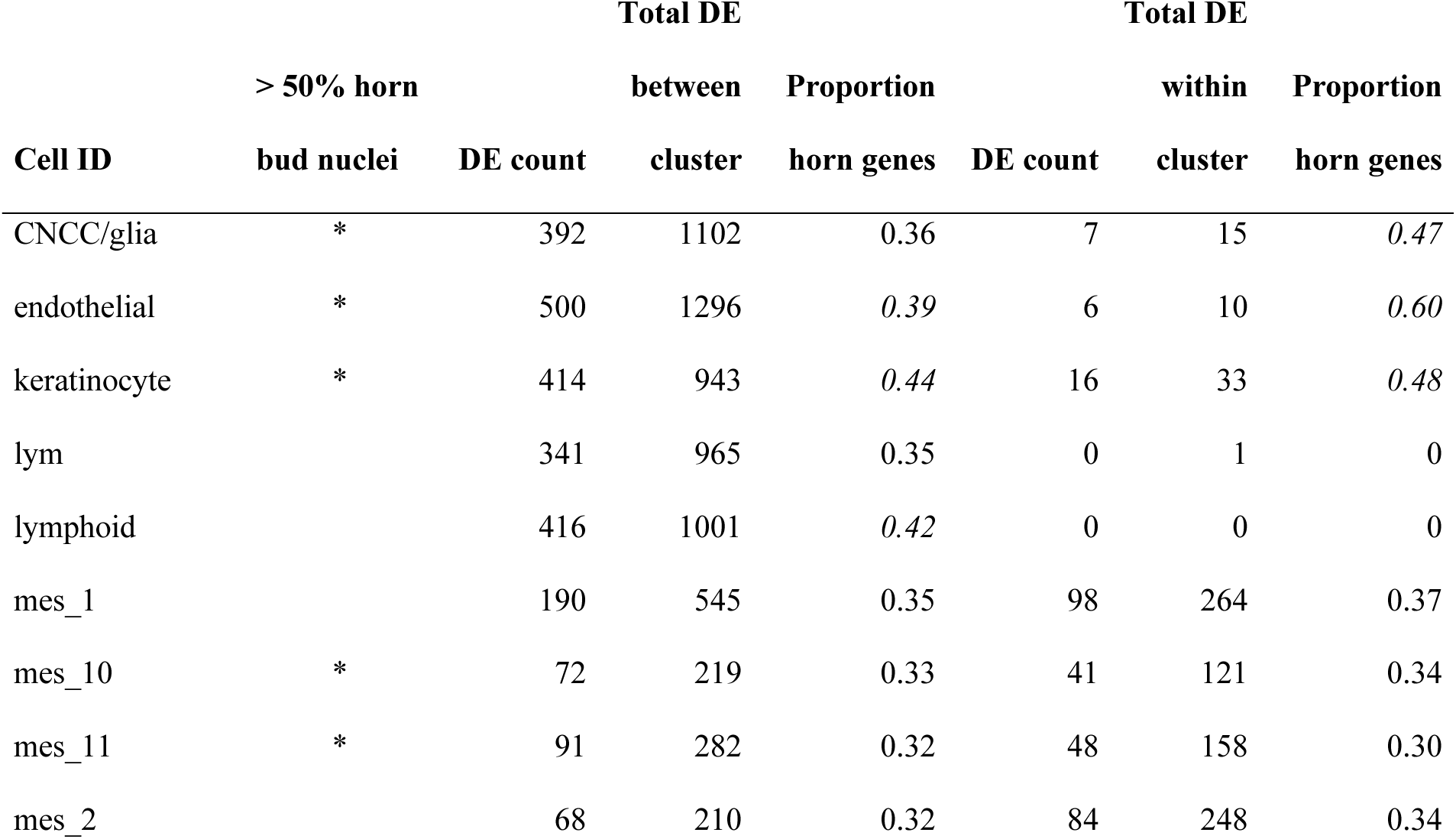
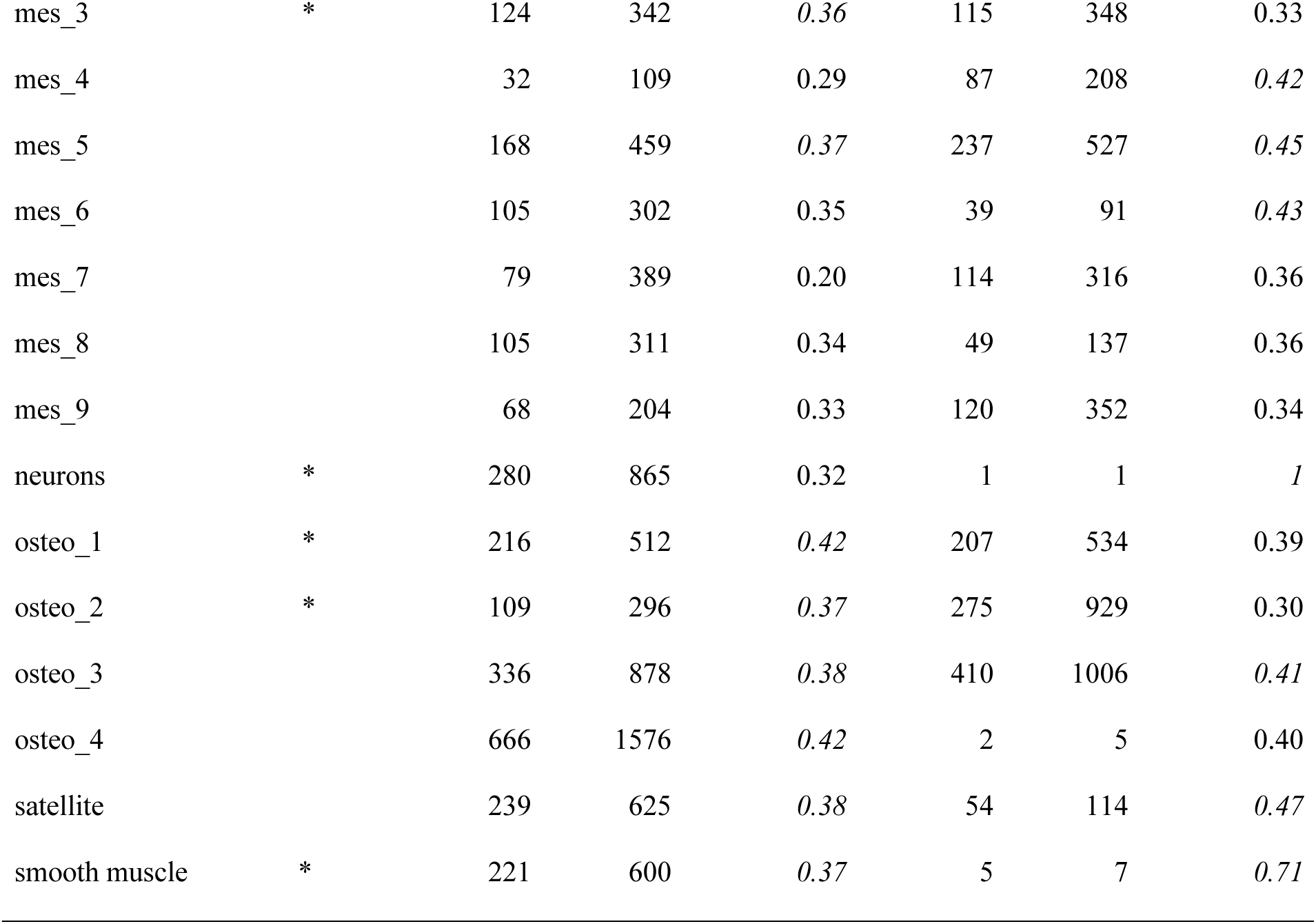
Proportions of putative horn formation genes differentially expressed (DE) between and within each cluster. Italicized values were greater than average proportions for the between (0.36) or within cluster (0.4) analysis before rounding.

| **Cell ID** | **> 50% horn bud nuclei** | **DE count** | **Total DE between cluster** | **Proportion horn genes** | **DE count** | **Total DE within cluster** | **Proportion horn genes** |
|---|---|---|---|---|---|---|---|
| CNCC/glia | * | 392 | 1102 | 0.36 | 7 | 15 | *0.47* |
| endothelial | * | 500 | 1296 | *0.39* | 6 | 10 | *0.60* |
| keratinocyte | * | 414 | 943 | *0.44* | 16 | 33 | *0.48* |
| lym |  | 341 | 965 | 0.35 | 0 | 1 | 0 |
| lymphoid |  | 416 | 1001 | *0.42* | 0 | 0 | 0 |
| mes_1 |  | 190 | 545 | 0.35 | 98 | 264 | 0.37 |
| mes_10 | * | 72 | 219 | 0.33 | 41 | 121 | 0.34 |
| mes_11 | * | 91 | 282 | 0.32 | 48 | 158 | 0.30 |
| mes_2 |  | 68 | 210 | 0.32 | 84 | 248 | 0.34 |
| mes_3 | * | 124 | 342 | *0.36* | 115 | 348 | 0.33 |
| mes_4 |  | 32 | 109 | 0.29 | 87 | 208 | *0.42* |
| mes_5 |  | 168 | 459 | *0.37* | 237 | 527 | *0.45* |
| mes_6 |  | 105 | 302 | 0.35 | 39 | 91 | *0.43* |
| mes_7 |  | 79 | 389 | 0.20 | 114 | 316 | 0.36 |
| mes_8 |  | 105 | 311 | 0.34 | 49 | 137 | 0.36 |
| mes_9 |  | 68 | 204 | 0.33 | 120 | 352 | 0.34 |
| neurons | * | 280 | 865 | 0.32 | 1 | 1 | *1* |
| osteo_1 | * | 216 | 512 | *0.42* | 207 | 534 | 0.39 |
| osteo_2 | * | 109 | 296 | *0.37* | 275 | 929 | 0.30 |
| osteo_3 |  | 336 | 878 | *0.38* | 410 | 1006 | *0.41* |
| osteo_4 |  | 666 | 1576 | *0.42* | 2 | 5 | 0.40 |
| satellite |  | 239 | 625 | *0.38* | 54 | 114 | *0.47* |
| smooth muscle | * | 221 | 600 | *0.37* | 5 | 7 | *0.71* |

## Discussion

Horn formation begins *in utero*, with horn bud tissues morphologically diverging from other facial skin as early as 58 days post conception (dpc) (Aldersey et al. 2024). We analyzed single-nucleus RNA expression in 70 dpc cattle horn buds and control skin to identify cell-level transcriptomic changes involved in early differentiation of the horn bud in cattle. Our results documented cranial neural crest origins for the horn bud, extensive expression of bone-formation genes in horn bud nuclei, and consistent expression of putative horn-forming genes in both horn bud and control skin nuclei.

### Cranial neural crest cells pattern the horn bud

A single cluster of nuclei, which we identified as potential CNCC/glia, provided our clearest evidence for cranial neural crest cell involvement in horn bud development. The CNCC/glia cluster had one of the most distinct differential expression profiles, with 1,102 differentially over- or underexpressed genes relative to all other nuclei. Although several of these genes are neural crest markers expressed in other clusters, the CNCC/glia cluster had a preponderance of marker genes for cranial neural crest cells, such as *SOX10*, *PAX3*, *DLX1*, and *DLX2*. These genes are markers of cranial neural crest induction, migration, and differentiation in craniofacial mesenchyme (Goulding et al. 1991; Aoki et al. 2003; Nelms and Labosky 2010). Multiple cranial neural crest marker genes also are marker genes of glia, including ones specifically involved in differentiation of neural crest into Schwann cells (Nelms and Labosky 2010), which complicates our assessment of this cluster’s identity. Our dissection included nervous tissue beneath the horn bud, and this cluster may represent cranial neural crest cells differentiating into glia. The bundles of nerves observed in other studies of fetal horn development (Wiener et al. 2015; Aldersey et al. 2024) likely belong to the cornual nerve, a branch of the trigeminal nerve; however, we did not find expression of *SMAD*s and *BMP4*, genes involved in growth of the trigeminal nerve (Méndez-Maldonado et al. 2020), in this cluster. Although we cannot distinguish precisely between cranial neural crest cells and glia in this cluster, the data overall support the presence of cranial neural crest cells in the horn bud at this stage. Paraxial mesoderm patterns the nearby parietal bone and could provide a plausible source for horn bud cells. We did not find differential expression of markers of paraxial mesoderm such as *MSGN1*, *DLL1*, *TBX6*, and *DUSP6* (Loh et al. 2016). Of these genes, only *DUSP6* was overexpressed (CNCC/glia cluster, vascular endothelial cluster, and osteogenic cluster 4). *DUSP6* is involved in FGF signaling (C. Li et al. 2007) and osteoclast formation (Zhang et al. 2021); this may suggest that some cells in the CNCC/glia and vascular endothelial clusters are instead osteoclast progenitors for osteogenic cluster 4. Although we found expression suggestive of cranial neural crest cells consistent with other studies of horn gene expression (Aldersey et al. 2024; Calamari and Flynn 2024), 70 dpc may be too late to detect neural crest cells that have not undergone some differentiation, as are the even earlier time points that have been studied (Aldersey et al. 2024). Studies of even earlier developmental stages are required to understand the neural crest patterning of the horn bud.

Within the CNCC/glia cluster, the horn bud nuclei and skin nuclei exhibited similar expression patterns, with only 15 differentially expressed genes between them. Overexpression of *NRN1* in the horn bud nuclei supports a potential nervous tissue interpretation for the cluster, as *NRN1* expression guides neuron migration (Zito et al. 2014). *NRN1* was differentially expressed at the between-cluster level as well, likely driven by the horn bud nuclei. That there were so few differences between the horn bud nuclei and control skin nuclei suggests that cranial neural crest/glial cell participation in the differentiation of the horn bud at 70 dpc is limited.

### Fetal horn bud nuclei have greater osteogenic activity

Although previous studies have not documented active bone formation in the horn bud prior to 70 dpc (Wiener et al. 2015; Aldersey et al. 2024), we nevertheless found nuclei expressing markers of osteogenic lineage cells. These nuclei clusters exhibited some of the most distinct expression patterns from other clusters. Osteogenic cluster 4, which we identified as potential osteoclasts, differentially expressed 1,576 genes, the highest of any cluster. Osteogenic cluster 3 differentially expressed 878 genes, well above the average number of differentially expressed genes between clusters (610 genes). The location of the horn bud on the frontal bone near the suture with the parietal bone also provides a potential source for cells in these clusters. Osteogenic cluster 2 expressed markers of bone-forming mesenchymal cells found in the coronal suture and bone marrow. Mesenchymal cells in the bone marrow are not part of the hematopoietic lineage, and produce bone, cartilage, and adipose like other mesenchyme populations (Krebsbach et al. 1999). This zone of active proliferation may have provided progenitors, osteoblasts, and osteoclasts in the developing horn tissues we studied. The proportion of nuclei from the horn bud and control skin assigned to these clusters varied widely. In osteogenic clusters 1 and 2, horn bud nuclei were the vast majority, while osteogenic clusters 3 and 4 were more evenly composed of horn bud and control skin nuclei. Osteogenic clusters 1 and 2 may be populations of cells with greater involvement in the horn bud development at 70 dpc and suggest at least the potential for greater contribution of cells from the coronal suture in the horn bud than in the rest of the frontal bone.

Among these osteogenic-lineage clusters we found some of the greatest distinction between horn bud nuclei and control skin nuclei. These differences were pronounced in osteogenic clusters 2 and 3, which had the second highest and highest numbers of within-cluster DE genes in the analysis, respectively, a major difference in the activity of osteogenic-lineage cells between the developing horn bud and control skin. Nearly all osteogenic cluster 2 horn bud nuclei overexpressed *RUNX2*, *PTN*, and *ZNF521*, three genes that regulate early differentiation of osteoblasts and osteoclasts (Shinji Imai et al. 1998; Matsubara et al. 2008; Komori 2010b; Addison et al. 2014; Wysokinski et al. 2015; X. Wang 2020). Horn bud nuclei in osteogenic cluster 3 all expressed ossification-related genes like *RUNX2*, *COL1A1* (Artigas et al. 2014), and *CHSY3* (Schneiders et al. 2012). *CHSY3*, through production of chondroitin sulfate in extracellular matrix, increases bone formation and expression of the ossification marker *ALPL* (Schneiders et al. 2012; Filipek-Górniok et al. 2013). We found *ALPL* overexpressed in osteogenic cluster 3 as well. Furthermore, horn bud nuclei in 13 clusters overexpressed *RUNX2* relative to the control skin nuclei in those clusters. Based on these gene expression differences within clusters, our results support the presence of osteoblasts and their progenitors in both horn bud and surrounding control skin, though they appear more active within the horn bud nuclei. Because the bony horn core in bovids does not begin to form until after the animal is born (Davis et al. 2011; Xu et al. 2026), any direct ossification at 70 dpc is likely related to the development of the frontal bone. In contrast, the osteoclast-like cells in osteogenic cluster 4 have few differentially expressed genes between horn buds and control skin and thus may have similar activity in both tissues at this stage.

We identified the potential vascular endothelial cell cluster based on Azimuth’s automated cell type annotations; significant overexpression of genes such as *VEGFC* (X. Li and Eriksson 2001) and enrichment of gene ontology terms like “vasculature development” (GO:0001944) further supported this annotation. The cluster had some of the strongest incoming signal strength for ANGPTL, ANGPT, and VEGF pathways in our cell-cell signaling results. Blood vessels and expression of genes for angiogenesis are important for normal bone formation (Gerber and Ferrara 2000; Street et al. 2002; Carano and Filvaroff 2003; Percival and Richtsmeier 2013). Although we expect to find developing blood vessels throughout the face, the nuclei in this cluster mainly came from the horn bud sample (approximately 75%), potentially suggesting greater presence of blood vessels, or at least cells expressing angiogenic genes, in that tissue. Although the cluster was not highly ranked in the PDGF pathway, *PDGFB* was overexpressed by the nuclei in this cluster and in osteogenic cluster 4, and cell-cell signaling analyses found that both osteogenic cluster 4 and the vascular endothelial cluster signaled to the mesenchymal cell clusters 1-11 and other osteogenic clusters 1-3 through the PDGFB-PDGFRA ligand-receptor pair. PDGFB signaling in pre-osteoclasts can induce bone formation (Han et al. 2018), further supporting the likely involvement of this cluster in bone formation.

### Tissue wide expression

Within the genes differentially expressed tissue-wide between horn bud and control cell nuclei, nine were significantly differentially overexpressed by at least half the horn bud nuclei. The genes with the highest log fold change also were significantly overexpressed within clusters (*ZNF521*, *PTN*, *ZFHX3*, *RERG*, *CACNA1C*), or both between and within clusters (*RUNX2*, *KIF26B*, *CADM1*, *DCC*). Tissue-wide genes that also were significantly expressed in the between-cluster analysis are from mesenchymal clusters 3 and 11, CNCC/glia, osteogenic cluster 1, and neurons; all with high proportions of horn bud nuclei. Concordance between tissue-wide and between-cluster DE results implies that expression in horn bud nuclei is high enough to outweigh any lower expression levels in control-skin nuclei. Tissue-wide patterns thus may be broadly expressed, but in these cases driven by specific cells within the cluster. The tissue-wide DE genes that also were significant in the within-cluster DE analysis but not the between-cluster DE analysis were shared with many clusters, indicating broad tissue-wide expression in horn bud nuclei regardless of cell type.

These genes with tissue-wide overexpression frequently relate broadly to bone formation, nerve development, and angiogenesis, such as *PTN* (Stoica et al. 2001; Deuel et al. 2002; Mikelis et al. 2009; S. Imai et al. 2009) and *ZFHX3* (Fu et al. 2020; Nolan et al. 2023; Pérez Baca et al. 2024; Gomez et al. 2024). *RERG* is growth inhibitor in some cancers (Finlin et al. 2001; Key et al. 2006) that also differentiates osteoblasts in the cranial vault from those found elsewhere in the body, and may relate to estrogen regulation of ALP (Rawlinson et al. 2009; Gharibi et al. 2018). *KIF26B* expression marks ectopic bone formation in soft tissues, but normal mesenchymal cells also express it as they differentiate into osteoblasts (Pickering et al. 2022). *CADM1* is a cellular adhesion gene (Sakurai-Yageta et al. 2009) with expression in late-stage differentiating osteoblasts that has been linked to bone mineral density (Sabik et al. 2020). Some of the genes are located in different tissues associated with bone beyond osteoblasts and osteoclasts; periosteum expresses *CACNA1C*, a gene that produces calcium ion channels (C. Cao et al. 2017). Finally, *DCC* induces cell death but also plays a role in axon guidance and cell adhesion in the presence of *NTN1* (Fazeli et al. 1997; Mehlen et al. 1998; Horn et al. 2013; Reynolds et al. 2018). Although this gene could relate to the nerve bundles that form under the developing horn bud (Wiener et al. 2015), we did not find significant expression of *NTN1*.

### Horn bud nuclei are not more likely to express putative horn-formation genes

We found significant differential expression of genes linked to horn formation in previous studies (Luan et al. 2023; Calamari and Flynn 2024). Distribution of these genes did not vary greatly from one cluster to another, as the cluster-specific expression results were 36% putative horn-formation genes on average, ranging from 20%-44%. There were not major differences in the expression of putative horn genes based on the proportion of horn bud nuclei contained by a cluster. Only six of the 10 clusters with greater than 50% horn bud nuclei had above-average expression of horn bud nuclei, suggesting that many of these genes may not be relevant at this stage, or may not play a significant role in horn development at all. The within-cluster differential expression results further support this pattern. Proportionally, horn bud nuclei deviated little from an average of 40% of differentially expressed genes appearing on the list of putative horn genes. The clusters with much higher or lower percentages of putative horn genes tended to have very few genes differentially expressed between the horn bud nuclei and control skin nuclei. In fact, six of the 10 clusters with greater than 50% horn bud nuclei had below-average proportions of DE putative horn forming genes in the within-cluster analysis.

Previous research on horn growth and formation frequently focuses on the gene *RXFP2*. Polled (genetically hornless) cattle have reduced *RXFP2* expression in the region where a horn bud forms in wildtype cattle (Allais-Bonnet et al. 2013; Aldersey et al. 2024). At 58 days, fetal cattle horn buds express *RXFP2* in peripheral nerves and epidermis (Aldersey et al. 2024). We found *RXFP2* overexpressed between mesenchymal clusters 3, 10, and 11 and all other clusters and in horn bud nuclei within mesenchymal clusters 1, 2, 4, 6, 7-9, all of which fit expression profiles of mesenchymal cells. Mesenchymal clusters 3, 10, and 11 may represent the same populations of cells that express *RXFP2* at 58 dpc, although our data supported a predominantly mesenchymal or stromal identity for each. Mesenchymal cluster 3 also overexpressed *ADAMTS3* and *SLC35F1*, markers of connective tissues surrounding peripheral nerves and non-myelinating Schwann cells, respectively (Yim et al. 2022). The only other cluster to overexpress *SLC35F1* was the putative neuron cluster. If mesenchymal clusters 3, 10, and 11 represent the nervous and epidermal tissues expressing *RXFP2* in the 58 dpc horn bud (Aldersey et al. 2024), our results suggest this gene achieves expression in additional horn bud cell types by 70 dpc.

Comparing our results to the studies of fetal and postnatal goat horn development characterized with single cell sequencing, we observed several differences that could point to species-specific variation in horn bud patterning. Goat horn bud development from embryonic day 50-70 appears to be initiated by nervous cells interacting with neural crest cells (Hegang Li et al. 2025). Although the study found expression patterns, including *SOX9,* that suggest chondrocytes were present in the frontal skin of the goat horn bud (Hegang Li et al. 2025), we found no cell clusters with significant chondrocyte gene expression patterns. Cranial vault cells differentiating into osteoblasts may transiently express chondrocyte markers like *ACAN* and *COL2A1* (Ting et al. 1993; Fang and Hall 1997; Nah et al. 2000). We found only the potential CNCC/glia nuclei cluster expressed *COL2A1* significantly; if these are in fact cranial neural crest cells, *COL2A1* expression may suggest they are differentiating into osteoblasts or suture mesenchymal cells (Sakagami et al. 2017). Postnatal horn development in goats begins in the first week, with mesenchymal cells expressing *ZEB2* and osteogenic genes prompting the formation of osteoblasts (Xu et al. 2026), and previous studies have shown loss of ZEB2 can result in polled cattle (Capitan et al. 2012). Horn bud nuclei in mesenchymal cluster 9 significantly overexpressed *ZEB2* in addition to osteoblast-linked genes *RUNX2*, *ZFHX3*, and *ACAN*. ZEB2 is a transcription factor with diverse roles in basic developmental processes like epithelial-to-mesenchymal transition (Gheldof et al. 2012), thus its expression in mesenchymal cluster 9 nuclei alone may not link it to the *ZEB2*-expressing population of mesenchymal cells in the postnatal goat horn. Additional studies of fetal horn bud development across multiple time points are required to understand if the *ZEB2*+ mesenchymal cells in the postnatal horn bud differentiate during fetal development and persist.

Among the putative horn-formation genes, several are overexpressed by horn bud nuclei within multiple clusters. *RUNX2*, *CADM1*, *PTN*, *ALX1*, and *COL8A1* were overexpressed by horn bud nuclei in 9 or more clusters each. Mesenchymal cluster 11 and osteogenic cluster 1 overexpressed *ALX1* relative to other clusters, as did horn bud nuclei in seven mesenchymal clusters, osteogenic clusters 1 and 3, and satellite cells. *ALX1* is required for patterning bones of the face and cranial vault (Uz et al. 2010; Iyyanar et al. 2022); it regulates neural crest cell migration in the face (Pini et al. 2020). Although expression of *ALX1* in tissues forming the frontal bone and surrounding structures is expected, the number of clusters in which it is significantly overexpressed by horn bud nuclei suggests greater activity in patterning the developing horn at this stage. *COL8A1* is expressed in epithelium, vascular endothelium, and mesenchyme (Kittelberger et al. 1990; Muragaki et al. 1992; Q. Li et al. 2025). As with *ALX1*, it was expressed in multiple mesenchymal clusters, plus the potential satellite cells.

Of the greatest potential for understanding early horn development are the putative horn genes that were *not* significantly differentially expressed in the horn bud nuclei. *BGLAP*, *FOXL2*, and *DLX6* have been linked to horn formation in both genomic and transcriptomic analyses of horn formation (Luan et al. 2023; Calamari and Flynn 2024). Given the strong expression of *RUNX2* in the horn bud nuclei and ongoing ossification of the frontal bone at this developmental stage, it is somewhat surprising that *BGLAP* (osteocalcin), a major extracellular matrix protein expressed by mature osteoblasts (Komori 2010a), is not significantly expressed. This likely reflects the immaturity of osteogenic lineage cells in our tissue. Mesenchymal cells induced into the osteoblast lineage by *RUNX2* form pre-osteoblasts, then immature osteoblasts; immature osteoblasts express *BGLAP* after *SPP1* expression starts (Komori 2010a). Only one of our clusters expressed *SPP1*. It is plausible that few osteogenic nuclei in this tissue are mature enough to express *BGLAP* at high enough levels to be detected in this analysis. *FOXL2* is overexpressed in polled intersex syndrome goats (Pailhoux et al. 2001) and in horn buds of both polled and horned fetal cattle at 90 dpc, potentially representing a genetic mechanism for the suppression of horn growth *in utero* (Allais-Bonnet et al. 2013). It’s lack of significant expression in our analysis may result from developmental sequencing; the tissues at 70 dpc are still differentiating, but they may not have begun growing sufficiently to necessitate *FOXL2* growth suppression. Future studies of multiple time points across cattle horn development should assess *FOXL2* expression patterns to understand its action during horn formation.

## Acknowledgments

This research was supported by a Beckman Young Investigator Award from the Arnold and Mabel Beckman Foundation (dx.doi.org/10.13039/100000997) awarded to ZTC. The authors thank D. Bobo, A. Chaudhry, D. Kitaygorodskiy, K. Tippens-Richan for manuscript feedback. The American Museum of Natural History Institute of Comparative Genomics provided access to cluster computing resources that supported this research.

## Data Availability

Raw sequencing output is in the National Center for Biotechnology Information Sequence Read Archive under project number [to be added upon acceptance]. Analysis scripts are available through GitHub [Zenodo DOI to GitHub repository to be added upon acceptance].

## Notes

### Competing Interest Statement

The authors have declared no competing interest.

## References

Addison, William N., Martin M. Fu, Helen X. Yang, et al. 2014. “Direct Transcriptional Repression of *Zfp423* by *Zfp521* Mediates a Bone Morphogenic Protein-Dependent Osteoblast versus Adipocyte Lineage Commitment Switch.” Molecular and Cellular Biology 34 (16): 3076–85. 10.1128/MCB.00185-14.

Aldersey, Johanna E., Tong Chen, Kiro Petrovski, John L. Williams, and Cynthia D. K. Bottema. 2024. “Histological Characterisation of the Horn Bud Region in 58 Day Old Bovine Fetuses.” The International Journal of Developmental Biology 68 (3): 117–26. 10.1387/ijdb.240040ja.

Aldersey, Johanna E., N. Liu, R. Tearle, et al. 2023. “Topologically Associating Domains in the POLLED Region Are the Same for Angus- and Brahman-Specific Hi-C Reads from F1 Hybrid Fetal Tissue.” Animal Genetics 54 (4): 536–43. 10.1111/age.13322.

Aldersey, Johanna E., T. S. Sonstegard, J. L. Williams, and C. D. K. Bottema. 2020. “Understanding the Effects of the Bovine POLLED Variants.” Animal Genetics 51 (2): 166–76. 10.1111/age.12915.

Allais-Bonnet, Aurélie, Cécile Grohs, Ivica Medugorac, et al. 2013. “Novel Insights into the Bovine Polled Phenotype and Horn Ontogenesis in Bovidae.” PLoS ONE 8 (5). 10.1371/journal.pone.0063512.

Aoki, Yoichiro, Natasha Saint-Germain, Michael Gyda, et al. 2003. “*Sox10* Regulates the Development of Neural Crest-Derived Melanocytes in *Xenopus*.” Developmental Biology 259 (1): 19–33. 10.1016/S0012-1606(03)00161-1.

Artigas, Natalia, Carlos Ureña, Edgardo Rodríguez-Carballo, José Luis Rosa, and Francesc Ventura. 2014. “Mitogen-Activated Protein Kinase (MAPK)-Regulated Interactions between *Osterix* and *Runx2* Are Critical for the Transcriptional Osteogenic Program *.” Journal of Biological Chemistry 289 (39): 27105–17. 10.1074/jbc.M114.576793.

Brenneman, R. A., S. K. Davis, J. O. Sanders, et al. 1996. “The Polled Locus Maps to BTA1 in a *Bos indicus* x *Bos taurus* Cross.” Journal of Heredity 87 (2): 156–61. 10.1093/oxfordjournals.jhered.a022975.

Calamari, Zachary T., and John J. Flynn. 2024. “Gene Expression Supports a Single Origin of Horns and Antlers in Hoofed Mammals.” Communications Biology 7 (1): 1–14. 10.1038/s42003-024-06134-4.

Cao, Chike, Yinshi Ren, Adam S. Barnett, et al. 2017. “Increased Ca^2+^ Signaling through Ca_V_1.2 Promotes Bone Formation and Prevents Estrogen Deficiency–Induced Bone Loss.” JCI Insight 2 (22). 10.1172/jci.insight.95512.

Cao, Junyue, Diana R. O’Day, Hannah A. Pliner, et al. 2020. “A Human Cell Atlas of Fetal Gene Expression.” Science 370 (6518): eaba7721. 10.1126/science.aba7721.

Capitan, Aurélien, Aurélie Allais-Bonnet, Alain Pinton, et al. 2012. “A 3.7 Mb Deletion Encompassing ZEB2 Causes a Novel Polled and Multisystemic Syndrome in the Progeny of a Somatic Mosaic Bull.” PLOS ONE 7 (11): e49084. 10.1371/journal.pone.0049084.

Carano, Richard A. D., and Ellen H. Filvaroff. 2003. “Angiogenesis and Bone Repair.” Drug Discovery Today 8 (21): 980–89. 10.1016/S1359-6446(03)02866-6.

Carlson, Marc. 2025. Org.Bt.Eg.Db: Genome Wide Annotation for Bovine. Released.

Chan, Wilson Cheuk Wing, Zhijia Tan, Michael Kai Tsun To, and Danny Chan. 2021. “Regulation and Role of Transcription Factors in Osteogenesis.” International Journal of Molecular Sciences 22 (11): 5445. 10.3390/ijms22115445.

Choudhary, Saket, and Rahul Satija. 2022. “Comparison and Evaluation of Statistical Error Models for scRNA-Seq.” Genome Biology 23 (1): 27. 10.1186/s13059-021-02584-9.

Davis, Edward Byrd, Katherine A. Brakora, and Andrew H. Lee. 2011. “Evolution of Ruminant Headgear: A Review.” Proceedings of the Royal Society B 278: 2857–65. 10.1098/rspb.2011.0938.

Deuel, Thomas F., Nan Zhang, Hsui-Jen Yeh, Inmaculada Silos-Santiago, and Zhao-Yi Wang. 2002. “Pleiotrophin: A Cytokine with Diverse Functions and a Novel Signaling Pathway.” Archives of Biochemistry and Biophysics 397 (2): 162–71. 10.1006/abbi.2001.2705.

Ding, Jiarui, Xian Adiconis, Sean K. Simmons, et al. 2020. “Systematic Comparison of Single-Cell and Single-Nucleus RNA-Sequencing Methods.” Nature Biotechnology 38 (6): 737–46. 10.1038/s41587-020-0465-8.

Dominik, S., J. M. Henshall, and B. J. Hayes. 2012. “A Single Nucleotide Polymorphism on Chromosome 10 Is Highly Predictive for the Polled Phenotype in Australian Merino Sheep.” Animal Genetics 43 (4): 468–70. 10.1111/j.1365-2052.2011.02271.x.

Fang, J., and Brian K. Hall. 1997. “Chondrogenic Cell Differentiation from Membrane Bone Periostea.” Anatomy and Embryology 196 (5): 349–62. 10.1007/s004290050104.

Fazeli, Amin, Stephanie L. Dickinson, Michelle L. Hermiston, et al. 1997. “Phenotype of Mice Lacking Functional Deleted in Colorectal Cancer (Dec) Gene.” Nature 386 (6627): 796–804. 10.1038/386796a0.

Filipek-Górniok, Beata, Katarina Holmborn, Tatjana Haitina, et al. 2013. “Expression of Chondroitin/Dermatan Sulfate Glycosyltransferases during Early Zebrafish Development.” Developmental Dynamics 242 (8): 964–75. 10.1002/dvdy.23981.

Finlin, Brian S., Chia-Ling Gau, Gretchen A. Murphy, et al. 2001. “RERG Is a Novel Ras-Related, Estrogen-Regulated and Growth-Inhibitory Gene in Breast Cancer *.” Journal of Biological Chemistry 276 (45): 42259–67. 10.1074/jbc.M105888200.

Fu, Changying, Na An, Jinming Liu, et al. 2020. “The Transcription Factor ZFHX3 Is Crucial for the Angiogenic Function of Hypoxia-Inducible Factor 1α in Liver Cancer Cells.” Journal of Biological Chemistry 295 (20): 7060–74. 10.1074/jbc.RA119.012131.

Gerber, Hans-Peter, and Napoleone Ferrara. 2000. “Angiogenesis and Bone Growth.” Trends in Cardiovascular Medicine 10 (5): 223–28. 10.1016/S1050-1738(00)00074-8.

Gharibi, Borzo, Mandeep S. Ghuman, Giuseppe Cama, Simon C. F. Rawlinson, Agamemnon E. Grigoriadis, and Francis J. Hughes. 2018. “Site-Specific Differences in Osteoblast Phenotype, Mechanical Loading Response and Estrogen Receptor-Related Gene Expression.” Molecular and Cellular Endocrinology 477 (December): 140–47. 10.1016/j.mce.2018.06.011.

Gheldof, Alexander, Paco Hulpiau, Frans van Roy, Bram De Craene, and Geert Berx. 2012. “Evolutionary Functional Analysis and Molecular Regulation of the ZEB Transcription Factors.” Cellular and Molecular Life Sciences 69 (15): 2527–41. 10.1007/s00018-012-0935-3.

Glatzer, Sabrina, Nina Johanna Merten, Claudia Dierks, Anne Wöhlke, Ute Philipp, and Ottmar Distl. 2013. “A Single Nucleotide Polymorphism within the Interferon Gamma Receptor 2 Gene Perfectly Coincides with Polledness in Holstein Cattle.” PLOS ONE 8 (6): e67992. 10.1371/journal.pone.0067992.

Gomez, Gustavo A., Anakha Udayakumar, Sheila Pourteymoor, Garrett Dennis, Weirong Xing, and Subburaman Mohan. 2024. “Evaluation of Potential Roles of Zinc Finger Homeobox 3 (Zfhx3) Expressed in Chondrocytes and Osteoblasts on Skeletal Growth in Mice.” Calcified Tissue International 115 (4): 445–54. 10.1007/s00223-024-01265-6.

Goulding, M. D., G. Chalepakis, U. Deutsch, J. R. Erselius, and P. Gruss. 1991. “Pax-3, a Novel Murine DNA Binding Protein Expressed during Early Neurogenesis.” The EMBO Journal 10 (5): 1135–47. 10.1002/j.1460-2075.1991.tb08054.x.

Grandin, Temple. 2010. Improving Animal Welfare: A Practical Approach. CABI.

Grau, Erwin Tramontin, Mathieu Charles, Maureen Féménia, Emmanuelle Rebours, Anne Vaiman, and Dominique Rocha. 2020. “Survey of Mitochondrial Sequences Integrated into the Bovine Nuclear Genome.” Scientific Reports 10 (1): 2077. 10.1038/s41598-020-59155-4.

Han, Yujiao, Xiuling You, Wenhui Xing, Zhong Zhang, and Weiguo Zou. 2018. “Paracrine and Endocrine Actions of Bone—the Functions of Secretory Proteins from Osteoblasts, Osteocytes, and Osteoclasts.” Bone Research 6 (1): 16. 10.1038/s41413-018-0019-6.

Hao, Yuhan, Stephanie Hao, Erica Andersen-Nissen, et al. 2021. “Integrated Analysis of Multimodal Single-Cell Data.” Cell 184 (13): 3573–3587.e29. 10.1016/j.cell.2021.04.048.

Hay, Stuart B., Kyle Ferchen, Kashish Chetal, H. Leighton Grimes, and Nathan Salomonis. 2018. “The Human Cell Atlas Bone Marrow Single-Cell Interactive Web Portal.” Experimental Hematology 68 (December): 51–61. 10.1016/j.exphem.2018.09.004.

He, Jian, Jing Yan, Jianfang Wang, et al. 2021. “Dissecting Human Embryonic Skeletal Stem Cell Ontogeny by Single-Cell Transcriptomic and Functional Analyses.” Cell Research 31 (7): 742–57. 10.1038/s41422-021-00467-z.

Horn, Katherine E., Stephen D. Glasgow, Delphine Gobert, et al. 2013. “DCC Expression by Neurons Regulates Synaptic Plasticity in the Adult Brain.” Cell Reports 3 (1): 173–85. 10.1016/j.celrep.2012.12.005.

Hu, Xiliu, Buying Han, Dehui Liu, et al. 2026. “RXFP2 Gene Variation Drives Horn Sexual Differences and Polledness in Sheep.” Genomics 118 (3): 111249. 10.1016/j.ygeno.2026.111249.

Imai, S., T. J. Heino, A. Hienola, et al. 2009. “Osteocyte-Derived HB-GAM (Pleiotrophin) Is Associated with Bone Formation and Mechanical Loading.” Bone 44 (5): 785–94. 10.1016/j.bone.2009.01.004.

Imai, Shinji, Marko Kaksonen, Erkki Raulo, et al. 1998. “Osteoblast Recruitment and Bone Formation Enhanced by Cell Matrix–Associated Heparin-Binding Growth-Associated Molecule (HB-GAM).” The Journal of Cell Biology 143 (4): 1113–28. 10.1083/jcb.143.4.1113.

Iyyanar, Paul P. R., Zhaoming Wu, Yu Lan, Yueh-Chiang Hu, and Rulang Jiang. 2022. “*Alx1* Deficient Mice Recapitulate Craniofacial Phenotype and Reveal Developmental Basis of ALX1-Related Frontonasal Dysplasia.” Frontiers in Cell and Developmental Biology 10 (January). 10.3389/fcell.2022.777887.

Jin, Suoqin, Christian F. Guerrero-Juarez, Lihua Zhang, et al. 2021. “Inference and Analysis of Cell-Cell Communication Using CellChat.” Nature Communications 12 (1): 1088. 10.1038/s41467-021-21246-9.

Jin, Suoqin, Maksim V. Plikus, and Qing Nie. 2025. “CellChat for Systematic Analysis of Cell–Cell Communication from Single-Cell Transcriptomics.” Nature Protocols 20 (1): 180–219. 10.1038/s41596-024-01045-4.

Key, Megan D., Douglas A. Andres, Channing J. Der, and Gretchen A. Repasky. 2006. “Characterization of RERG: An Estrogen-Regulated Tumor Suppressor Gene.” In Regulators and Effectors of Small GTPases: Ras Family, vol. 407. Methods in Enzymology. Academic Press. 10.1016/S0076-6879(05)07041-2.

Kittelberger, Reinhold, Paul F. Davis, David W. Flynn, and Nicholas S. Greenhill. 1990. “Distribution of Type Viii Collagen in Tissues: An Immunohistochemical Study.” Connective Tissue Research 24 (3–4): 303–18. 10.3109/03008209009152157.

Komori, Toshihisa. 2010a. “Regulation of Bone Development and Extracellular Matrix Protein Genes by RUNX2.” Cell and Tissue Research 339 (1): 189–95. 10.1007/s00441-009-0832-8.

Komori, Toshihisa. 2010b. “Regulation of Osteoblast and Odontoblast Differentiation by RUNX2.” Journal of Oral Biosciences 52 (1): 22–25. 10.1016/S1349-0079(10)80004-0.

Krebsbach, P. H., S. A. Kuznetsov, P. Bianco, and P. G. Robey. 1999. “Bone Marrow Stromal Cells: Characterization and Clinical Application.” Critical Reviews in Oral Biology and Medicine: An Official Publication of the American Association of Oral Biologists 10 (2): 165–81. 10.1177/10454411990100020401.

Li, Chaoying, Daryl A. Scott, Ekaterina Hatch, Xiaoyan Tian, and Suzanne L. Mansour. 2007. “Dusp6 (Mkp3) Is a Negative Feedback Regulator of FGF-Stimulated ERK Signaling during Mouse Development.” Development 134 (1): 167–76. 10.1242/dev.02701.

Li, Hao, Yuchen He, Yangshuo Hu, et al. 2026. “Sheep Horn Development Revealed by Multi-Tissue and Cross-Species Transcriptomic Analysis.” Animal Research and One Health, ahead of print. 10.1002/aro2.70076.

Li, Hegang, Mengmeng Du, Xiaokun Lin, et al. 2025. “Multiple Cell Types Guided by Neurocytes Orchestrate Horn Bud Initiation in Dairy Goats.” Genetics Selection Evolution 57 (1): 34. 10.1186/s12711-025-00981-3.

Li, Jia, Yu Shyr, and Qi Liu. 2024. “aKNNO: Single-Cell and Spatial Transcriptomics Clustering with an Optimized Adaptive k-Nearest Neighbor Graph.” Genome Biology 25 (1): 203. 10.1186/s13059-024-03339-y.

Li, Qian, Lifang Ye, Sriharsha Talapaneni, et al. 2025. “COL8A1 Regulates Endothelial Phenotype in Inflammatory Endothelial-to-Mesenchymal Transition.” American Journal of Physiology-Heart and Circulatory Physiology 329 (5): H1331–46. 10.1152/ajpheart.00339.2025.

Li, Xuri, and Ulf Eriksson. 2001. “Novel VEGF Family Members: VEGF-B, VEGF-C and VEGF-D.” The International Journal of Biochemistry & Cell Biology 33 (4): 421–26. 10.1016/S1357-2725(01)00027-9.

Loh, Kyle M., Angela Chen, Pang Wei Koh, et al. 2016. “Mapping the Pairwise Choices Leading from Pluripotency to Human Bone, Heart, and Other Mesoderm Cell Types.” Cell 166 (2) : 451–67. 10.1016/j.cell.2016.06.011.

Luan, Yuanyuan, Shangjie Wu, Mingkun Wang, et al. 2023. “Identification of Critical Genes for Ovine Horn Development Based on Transcriptome during the Embryonic Period.” Biology 12 (4): 591. 10.3390/biology12040591.

Lühken, Gesine, Stefan Krebs, Sophie Rothammer, et al. 2016. “The 1.78-Kb Insertion in the 3’-Untranslated Region of RXFP2 Does Not Segregate with Horn Status in Sheep Breeds with Variable Horn Status.” Genetics, Selection, Evolution: GSE 48 (1): 78. 10.1186/s12711-016-0256-3.

Matsubara, Takuma, Kumiko Kida, Akira Yamaguchi, et al. 2008. “BMP2 Regulates *Osterix* through *Msx2* and *Runx2* during Osteoblast Differentiation.” Journal of Biological Chemistry 283 (43): 29119–25. 10.1074/jbc.M801774200.

Medugorac, Ivica, Doris Seichter, Alexander Graf, et al. 2012. “Bovine Polledness – An Autosomal Dominant Trait with Allelic Heterogeneity.” PLoS ONE 7 (6). 10.1371/journal.pone.0039477.

Mehlen, Patrick, Shahrooz Rabizadeh, Scott J. Snipas, Nuria Assa-Munt, Guy S. Salvesen, and Dale E. Bredesen. 1998. “The DCC Gene Product Induces Apoptosis by a Mechanism Requiring Receptor Proteolysis.” Nature 395 (6704): 801–4. 10.1038/27441.

Méndez-Maldonado, Karla, Guillermo A. Vega-López, Manuel J. Aybar, and Iván Velasco. 2020. “Neurogenesis From Neural Crest Cells: Molecular Mechanisms in the Formation of Cranial Nerves and Ganglia.” Frontiers in Cell and Developmental Biology 8 (August): 635. 10.3389/fcell.2020.00635.

Mikelis, Constantinos, Evanthia Sfaelou, Marina Koutsioumpa, Nelly Kieffer, and Evangelia Papadimitriou. 2009. “Integrin Alpha(v)Beta(3) Is a Pleiotrophin Receptor Required for Pleiotrophin-Induced Endothelial Cell Migration through Receptor Protein Tyrosine Phosphatase Beta/Zeta.” FASEB Journal: Official Publication of the Federation of American Societies for Experimental Biology 23 (5): 1459–69. 10.1096/fj.08-117564.

Muragaki, Yasuteru, Chiyo Shiota, Masaya Inoue, Akira Ooshima, Bjorn Reino Olsen, and Yoshifumi Ninomiya. 1992. “Α1(VIII)-Collagen Gene Transcripts Encode a Short-Chain Collagen Polypeptide and Are Expressed by Various Epithelial, Endothelial and Mesenchymal Cells in Newborn Mouse Tissues.” European Journal of Biochemistry 207 (3) : 895–902. 10.1111/j.1432-1033.1992.tb17122.x.

Nah, Hyun-Duck, Maurizio Pacifici, Louis C. Gerstenfeld, Sherrill L. Adams, and Thorsten Kirsch. 2000. “Transient Chondrogenic Phase in the Intramembranous Pathway During Normal Skeletal Development.” Journal of Bone and Mineral Research 15 (3): 522–33. 10.1359/jbmr.2000.15.3.522.

Nelms, Brian L., and Patricia A. Labosky. 2010. Transcriptional Control of Neural Crest Development. Developmental Biology. Morgan & Claypool Life Sciences. http://www.ncbi.nlm.nih.gov/books/NBK53145/.

Nolan, Patrick M., Gareth Banks, Nora Bourbia, et al. 2023. “A Missense Mutation in Zinc Finger Homeobox-3 (ZFHX3) Impedes Growth and Alters Metabolism and Hypothalamic Gene Expression in Mice.” The FASEB Journal 37 (10): e23189. 10.1096/fj.202201829R.

Pailhoux, Eric, Bernard Vigier, Stéphane Chaffaux, et al. 2001. “A 11.7-Kb Deletion Triggers Intersexuality and Polledness in Goats.” Nature Genetics 29 (4): 453–58. 10.1038/ng769.

Pan, Zhangyuan, Shengdi Li, Qiuyue Liu, et al. 2018. “Whole-Genome Sequences of 89 Chinese Sheep Suggest Role of RXFP2 in the Development of Unique Horn Phenotype as Response to Semi-Feralization.” GigaScience 7 (4): giy019. 10.1093/gigascience/giy019.

Percival, Christopher J., and Joan T. Richtsmeier. 2013. “Angiogenesis and Intramembranous Osteogenesis.” Developmental Dynamics 242 (8): 909–22. 10.1002/dvdy.23992.

Pérez Baca, María del Rocío, Eva Z. Jacobs, Lies Vantomme, et al. 2024. “Haploinsufficiency of ZFHX3, Encoding a Key Player in Neuronal Development, Causes Syndromic Intellectual Disability.” The American Journal of Human Genetics 111 (3): 509–28. 10.1016/j.ajhg.2024.01.013.

Pickering, George A. E., Favour Felix-Ilemhenbhio, Matthew J. Clark, et al. 2022. “The Kinesin Gene KIF26B Modulates the Severity of Post-Traumatic Heterotopic Ossification.” International Journal of Molecular Sciences 23 (16): 9203. 10.3390/ijms23169203.

Pini, Jonathan, Janina Kueper, Yiyuan David Hu, et al. 2020. “ALX1-related Frontonasal Dysplasia Results from Defective Neural Crest Cell Development and Migration.” EMBO Molecular Medicine 12 (10): EMMM202012013. 10.15252/emmm.202012013.

Prayaga, K. C. 2007. “Genetic Options to Replace Dehorning in Beef Cattle - a Review.” Australian Journal of Agricultural Research 58 (1): 1–8. 10.1071/AR06044.

Qin, Xin, Qing Jiang, Toshihiro Miyazaki, and Toshihisa Komori. 2019. “Runx2 Regulates Cranial Suture Closure by Inducing Hedgehog, Fgf, Wnt and Pthlh Signaling Pathway Gene Expressions in Suture Mesenchymal Cells.” Human Molecular Genetics 28 (6): 896–911. 10.1093/hmg/ddy386.

Rawlinson, Simon C. F., Ian J. McKay, Mandeep Ghuman, et al. 2009. “Adult Rat Bones Maintain Distinct Regionalized Expression of Markers Associated with Their Development.” PLOS ONE 4 (12): e8358. 10.1371/journal.pone.0008358.

Reynolds, Lauren M., Matthew Pokinko, Angélica Torres-Berrío, et al. 2018. “DCC Receptors Drive Prefrontal Cortex Maturation by Determining Dopamine Axon Targeting in Adolescence.” *Biological Psychiatry*, Early Life Environments and Later Vulnerabilities, vol. 83 (2): 181–92. 10.1016/j.biopsych.2017.06.009.

Sabik, Olivia L., Gina M. Calabrese, Eric Taleghani, Cheryl L. Ackert-Bicknell, and Charles R. Farber. 2020. “Identification of a Core Module for Bone Mineral Density through the Integration of a Co-Expression Network and GWAS Data.” Cell Reports 32 (11). 10.1016/j.celrep.2020.108145.

Sakagami, N., W. Ono, and N. Ono. 2017. “Diverse Contribution of Col2a1-Expressing Cells to the Craniofacial Skeletal Cell Lineages.” Orthodontics & Craniofacial Research 20 (S1): 44–49. 10.1111/ocr.12168.

Sakurai-Yageta, Mika, Mari Masuda, Yumi Tsuboi, Akihiko Ito, and Yoshinori Murakami. 2009. “Tumor Suppressor CADM1 Is Involved in Epithelial Cell Structure.” Biochemical and Biophysical Research Communications 390 (3): 977–82. 10.1016/j.bbrc.2009.10.088.

Schneiders, Wolfgang, Claudia Rentsch, Sebastian Rehberg, Susanne Rein, Hans Zwipp, and Stefan Rammelt. 2012. “Effect of Chondroitin Sulfate on Osteogenetic Differentiation of Human Mesenchymal Stem Cells.” Materials Science and Engineering: C 32 (7): 1926–30. 10.1016/j.msec.2012.05.036.

Simon, Rebecca, Cord Drögemüller, and Gesine Lühken. 2022. “The Complex and Diverse Genetic Architecture of the Absence of Horns (Polledness) in Domestic Ruminants, Including Goats and Sheep.” Genes 13 (5): 5. 10.3390/genes13050832.

Stoica, G. E., A. Kuo, A. Aigner, et al. 2001. “Identification of Anaplastic Lymphoma Kinase as a Receptor for the Growth Factor Pleiotrophin.” The Journal of Biological Chemistry 276 (20): 16772–79. 10.1074/jbc.M010660200.

Street, John, Min Bao, Leo deGuzman, et al. 2002. “Vascular Endothelial Growth Factor Stimulates Bone Repair by Promoting Angiogenesis and Bone Turnover.” Proceedings of the National Academy of Sciences 99 (15): 9656–61. 10.1073/pnas.152324099.

Ting, Kang, Lee Ann Petropulos, Masaru Iwatsuki, and Ichiro Dr. Nishimura. 1993. “Altered Cartilage Phenotype Expressed during Intramembranous Bone Formation.” Journal of Bone and Mineral Research 8 (11): 1377–87. 10.1002/jbmr.5650081112.

Uz, Elif, Yasemin Alanay, Dilek Aktas, et al. 2010. “Disruption of ALX1 Causes Extreme Microphthalmia and Severe Facial Clefting: Expanding the Spectrum of Autosomal-Recessive ALX-Related Frontonasal Dysplasia.” The American Journal of Human Genetics 86 (5): 789–96. 10.1016/j.ajhg.2010.04.002.

Wang, James Z., Zhidian Du, Rapeeporn Payattakool, Philip S. Yu, and Chin-Fu Chen. 2007. “A New Method to Measure the Semantic Similarity of GO Terms.” Bioinformatics 23 (10): 1274–81. 10.1093/bioinformatics/btm087.

Wang, Xu. 2020. “Pleiotrophin: Activity and Mechanism.” Advances in Clinical Chemistry 98: 51–89. 10.1016/bs.acc.2020.02.003.

Wang, Yu, Chenzhou Zhang, Nini Wang, et al. 2019. “Genetic Basis of Ruminant Headgear and Rapid Antler Regeneration.” Science 364 (6446). 10.1126/science.aav6335.

Wiener, Dominique Judith, Natalie Wiedemar, Monika Maria Welle, and Cord Drögemüller. 2015. “Novel Features of the Prenatal Horn Bud Development in Cattle (*Bos taurus*).” PLOS ONE 10 (5): e0127691. 10.1371/journal.pone.0127691.

Wysokinski, Daniel, Elzbieta Pawlowska, and Janusz Blasiak. 2015. “RUNX2: A Master Bone Growth Regulator That May Be Involved in the DNA Damage Response.” DNA and Cell Biology 34 (5): 305–15. 10.1089/dna.2014.2688.

Xu, Xiaoli, Peijie Zeng, Zibo Liu, et al. 2026. “A Single-Cell Transcriptomic Atlas Identifies Key Progenitor Populations Driving Postnatal Horn Bud Development in Goats (Capra Hircus).” Communications Biology, ahead of print, April 21. 10.1038/s42003-026-10068-4.

Yim, Aldrin KY, Peter L. Wang, John R. Bermingham Jr, et al. 2022. “Disentangling Glial Diversity in Peripheral Nerves at Single-Nuclei Resolution.” Nature Neuroscience 25 (2): 238–51.

Yu, Guangchuang, Li-Gen Wang, Yanyan Han, and Qing-Yu He. 2012. “clusterProfiler: An R Package for Comparing Biological Themes Among Gene Clusters.” OMICS: A Journal of Integrative Biology 16 (5): 284–87. 10.1089/omi.2011.0118.

Zhang, Boya, Putao Yuan, Guang Xu, et al. 2021. “DUSP6 Expression Is Associated with Osteoporosis through the Regulation of Osteoclast Differentiation via ERK2/Smad2 Signaling.” Cell Death & Disease 12 (9): 825. 10.1038/s41419-021-04110-y.

Zito, Arianna, Daniele Cartelli, Graziella Cappelletti, et al. 2014. “Neuritin 1 Promotes Neuronal Migration.” Brain Structure and Function 219 (1): 105–18. 10.1007/s00429-012-0487-1.

