## Supplementary Figures S1-S23 for "Single nucleus RNA sequencing distinguishes early cell types and expression patterns in the fetal cattle horn bud"

[1] Baruch College, City University of New York, Department of Natural Sciences, New York, NY
[2] The Graduate Center, City University of New York, Program in Biology, New York, NY
[3] University of Southern California, Department of Biology, Los Angeles, CA
[4] Tauro College of Dental Medicine, Albuquerque, NM
[5] Washington State University, Department of Veterinary Microbiology and Pathology, Pullman, WA
[6] University of Idaho; Department of Animal, Veterinary and Food Sciences; Moscow, ID
[7] Washington State University, Department of Animal Sciences, Pullman, WA
[8] University of Missouri, Division of Animal Sciences, Columbia, MO
*Corresponding author

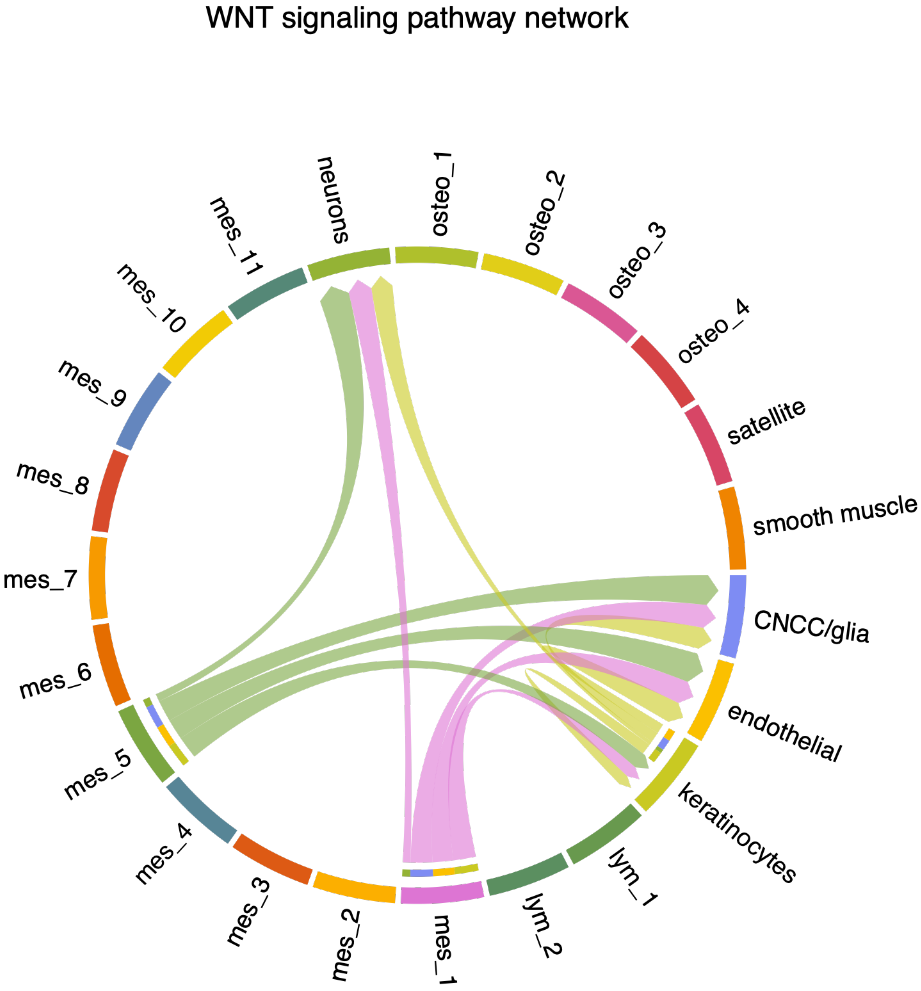


Figure 1 – Network diagrams showing ligand-receptor expression in the WNT signaling pathway. Ligands expressed by a cluster are marked with boxes colored by the corresponding target cluster. Receptors expression is denoted with pointed lines in the color of the source ligand. Abbreviations: CNCC = cranial neural crest cells, endothelial = vascular endothelial, lym = lymphatic endothelium, mes = mesenchymal, osteo = osteogenic.

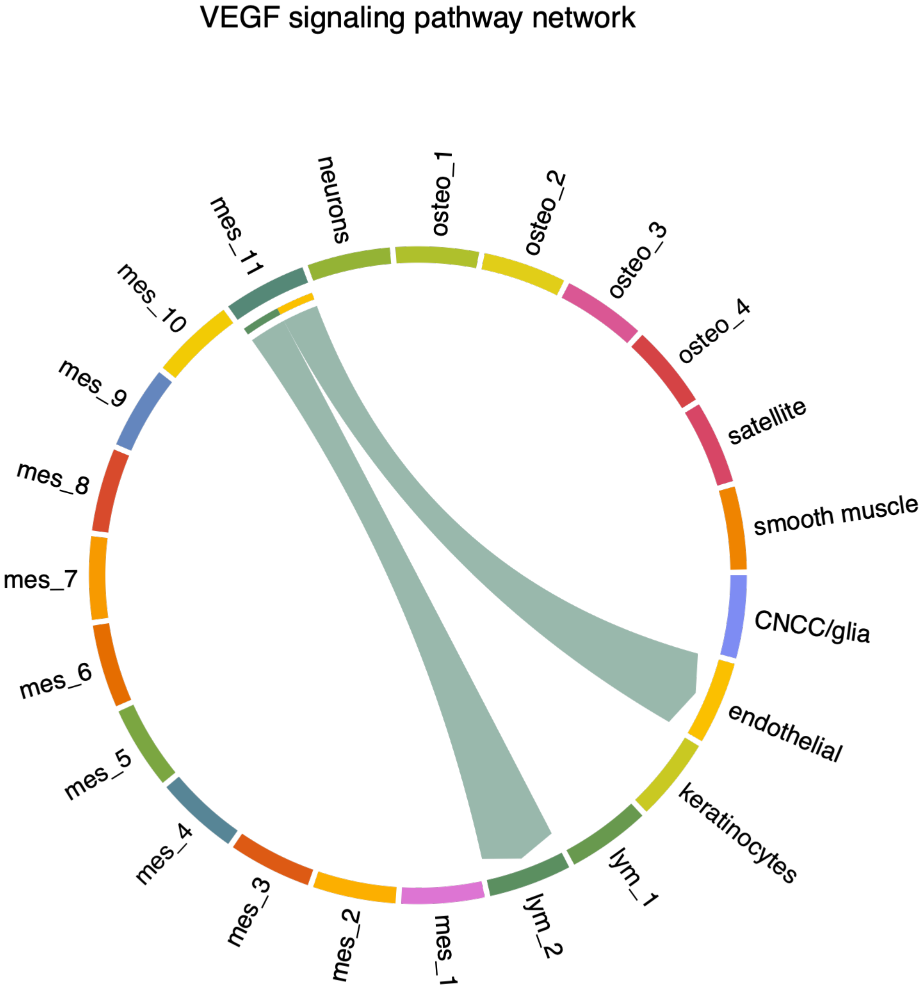


Figure 2 – Network diagrams showing ligand-receptor expression in the VEGF signaling pathway. Ligands expressed by a cluster are marked with boxes colored by the corresponding target cluster. Receptors expression is denoted with pointed lines in the color of the source ligand. Abbreviations: CNCC = cranial neural crest cells, endothelial = vascular endothelial, lym = lymphatic endothelium, mes = mesenchymal, osteo = osteogenic.

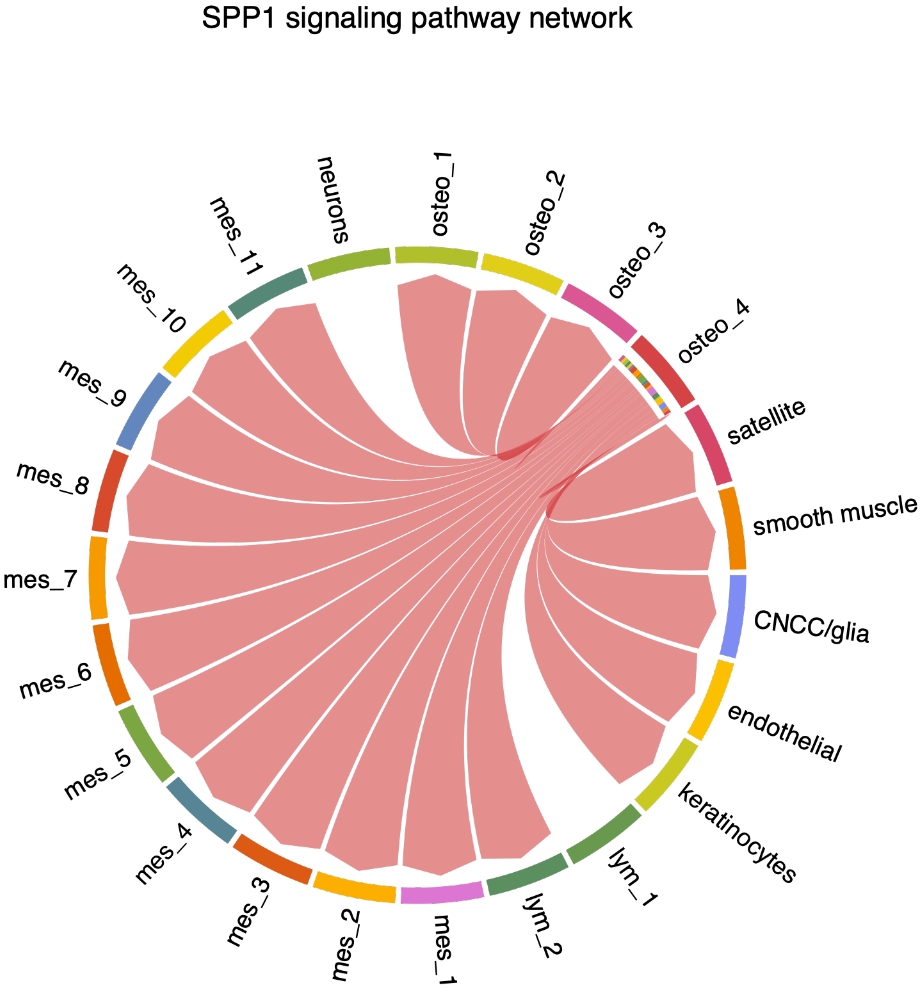


Figure 3 – Network diagrams showing ligand-receptor expression in the Spp1 signaling pathway. Ligands expressed by a cluster are marked with boxes colored by the corresponding target cluster. Receptors expression is denoted with pointed lines in the color of the source ligand. Abbreviations: CNCC = cranial neural crest cells, endothelial = vascular endothelial, lym = lymphatic endothelium, mes = mesenchymal, osteo = osteogenic.

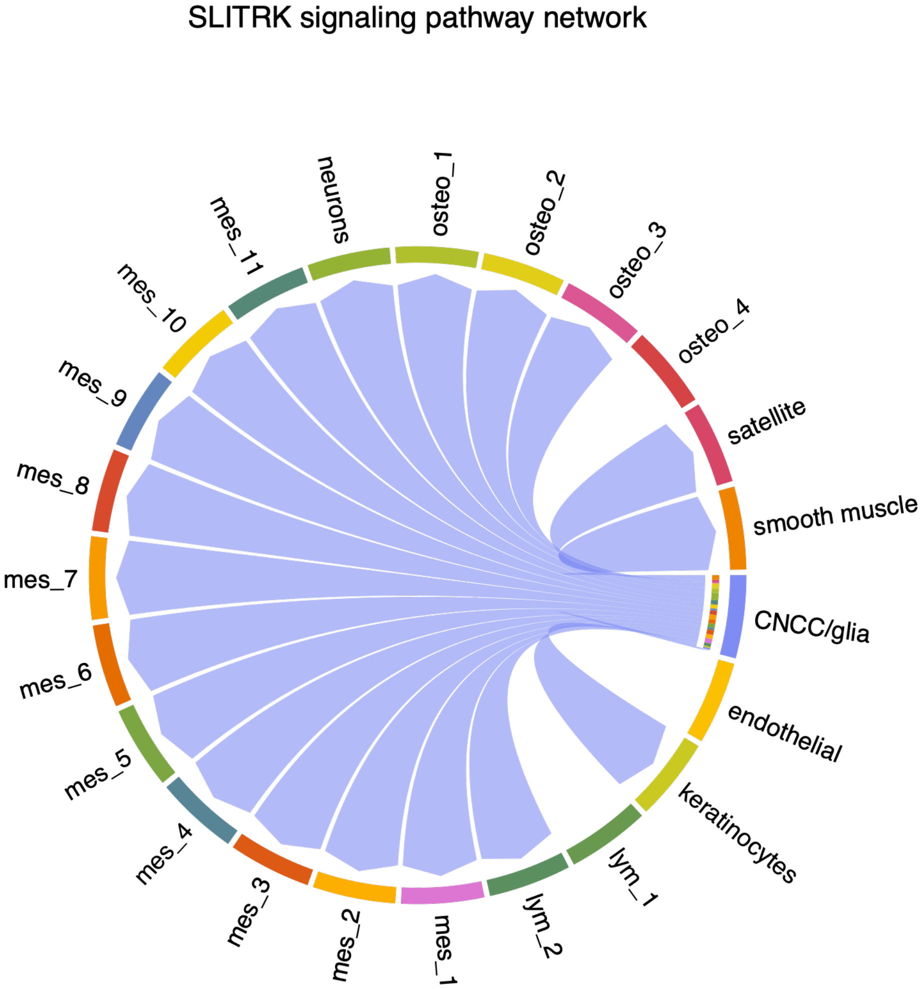


Figure 4 – Network diagrams showing ligand-receptor expression in the SLITRK signaling pathway. Ligands expressed by a cluster are marked with boxes colored by the corresponding target cluster. Receptors expression is denoted with pointed lines in the color of the source ligand. Abbreviations: CNCC = cranial neural crest cells, endothelial = vascular endothelial, lym = lymphatic endothelium, mes = mesenchymal, osteo = osteogenic.

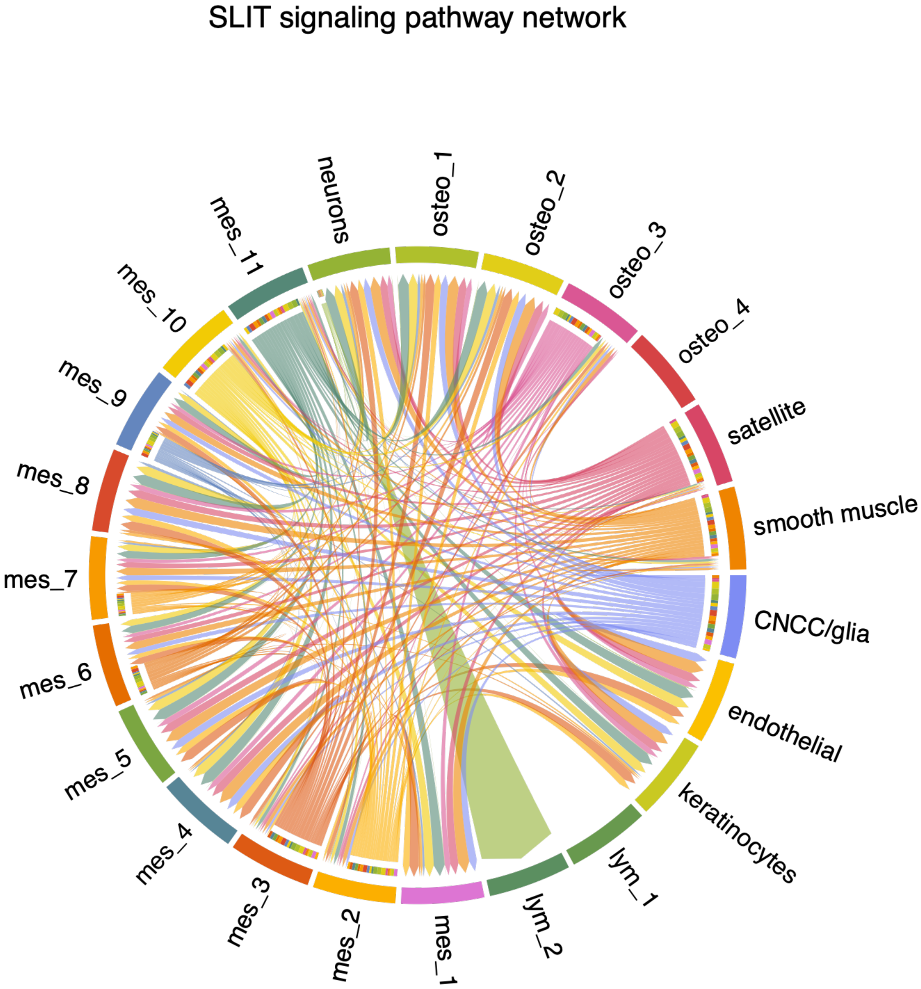


Figure 5 – Network diagrams showing ligand-receptor expression in the SLIT signaling pathway. Ligands expressed by a cluster are marked with boxes colored by the corresponding target cluster. Receptors expression is denoted with pointed lines in the color of the source ligand. Abbreviations: CNCC = cranial neural crest cells, endothelial = vascular endothelial, lym = lymphatic endothelium, mes = mesenchymal, osteo = osteogenic.

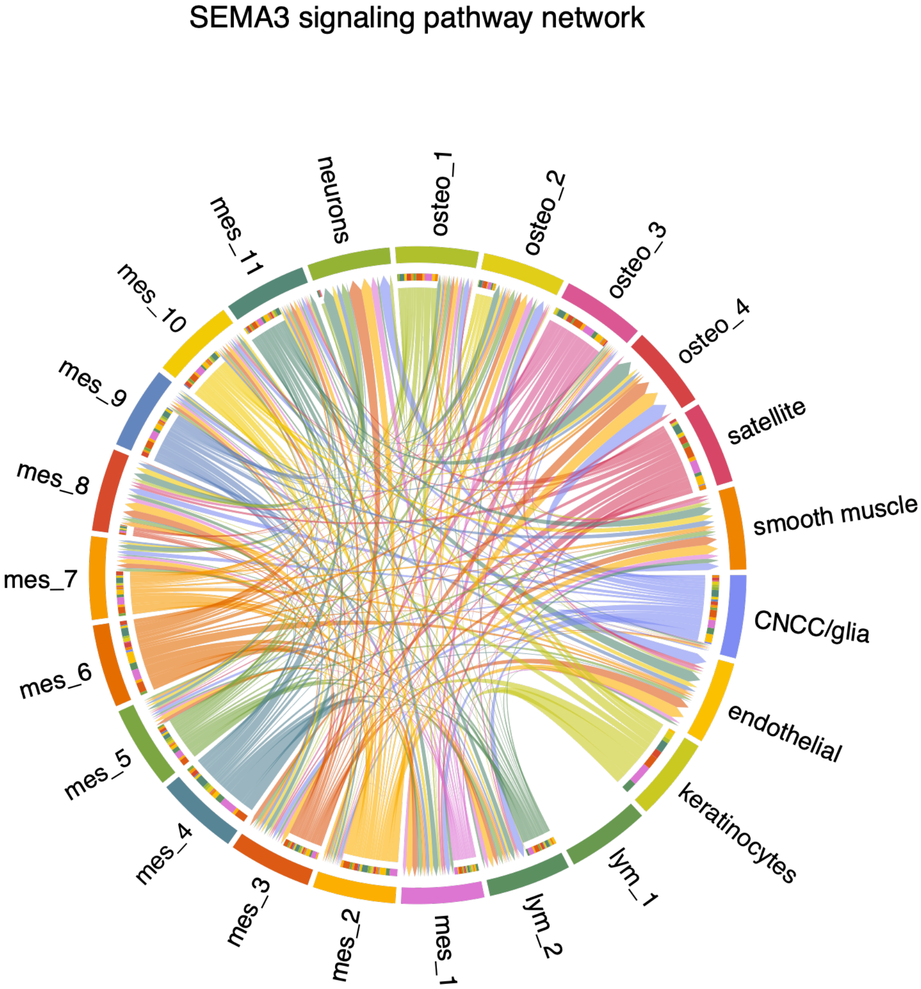


Figure 6 – Network diagrams showing ligand-receptor expression in the SEMA3 signaling pathway. Ligands expressed by a cluster are marked with boxes colored by the corresponding target cluster. Receptors expression is denoted with pointed lines in the color of the source ligand. Abbreviations: CNCC = cranial neural crest cells, endothelial = vascular endothelial, lym = lymphatic endothelium, mes = mesenchymal, osteo = osteogenic.

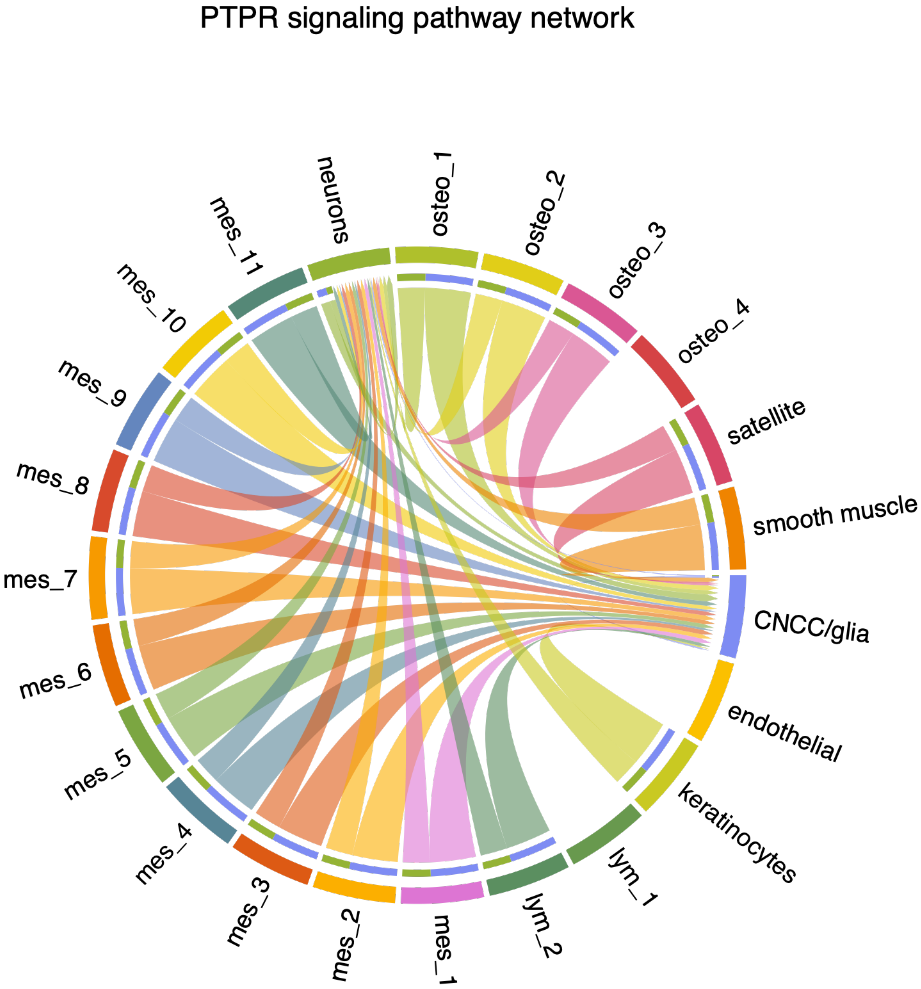



Figure 7 – Network diagrams showing ligand-receptor expression in the PTPR signaling pathway. Ligands expressed by a cluster are marked with boxes colored by the corresponding target cluster. Receptors expression is denoted with pointed lines in the color of the source ligand. Abbreviations: CNCC = cranial neural crest cells, endothelial = vascular endothelial, lym = lymphatic endothelium, mes = mesenchymal, osteo = osteogenic.

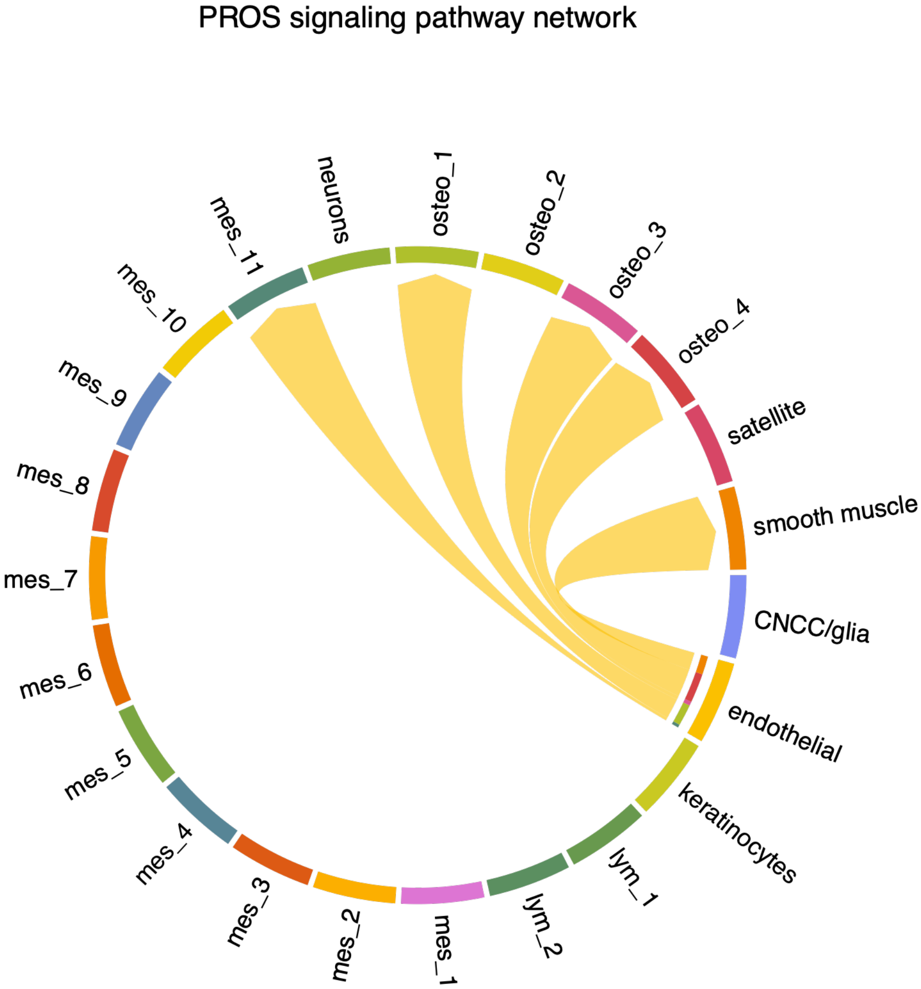


Figure 8 – Network diagrams showing ligand-receptor expression in the PROS signaling pathway. Ligands expressed by a cluster are marked with boxes colored by the corresponding target cluster. Receptors expression is denoted with pointed lines in the color of the source ligand. Abbreviations: CNCC = cranial neural crest cells, endothelial = vascular endothelial, lym = lymphatic endothelium, mes = mesenchymal, osteo = osteogenic.

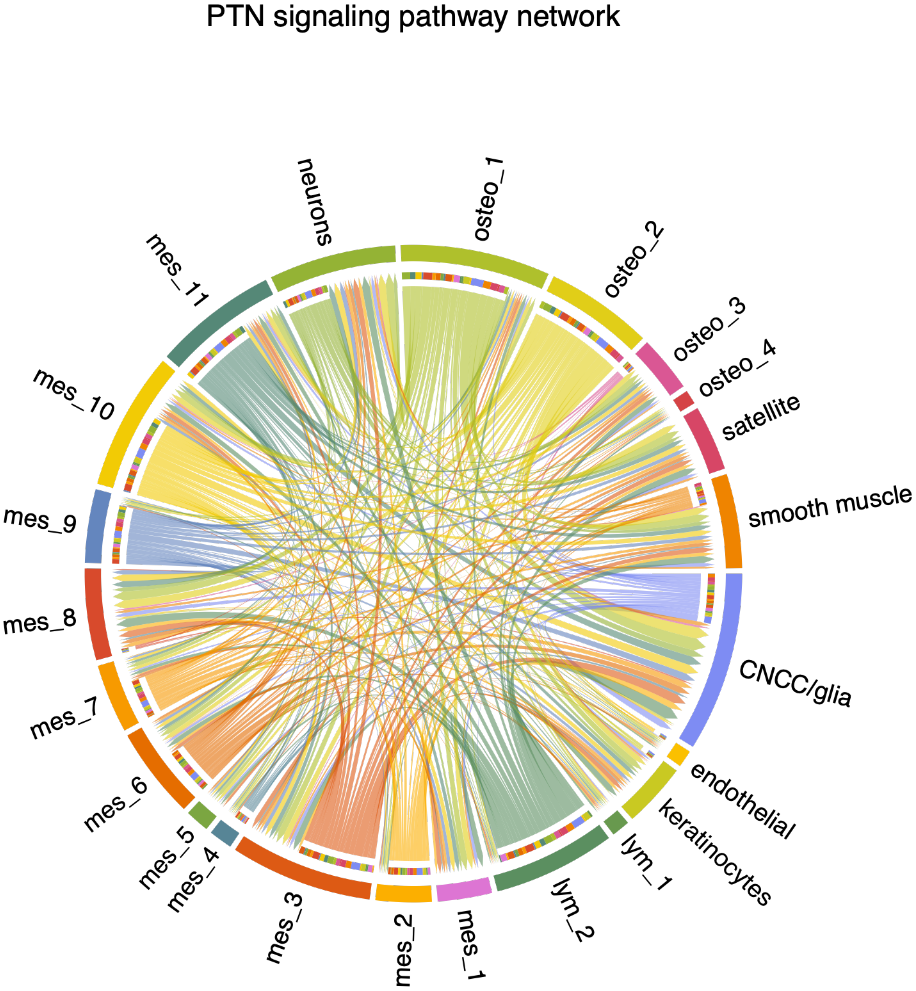


Figure 9 – Network diagrams showing ligand-receptor expression in the PTN signaling pathway. Ligands expressed by a cluster are marked with boxes colored by the corresponding target cluster. Receptors expression is denoted with pointed lines in the color of the source ligand. Abbreviations: CNCC = cranial neural crest cells, endothelial = vascular endothelial, lym = lymphatic endothelium, mes = mesenchymal, osteo = osteogenic.

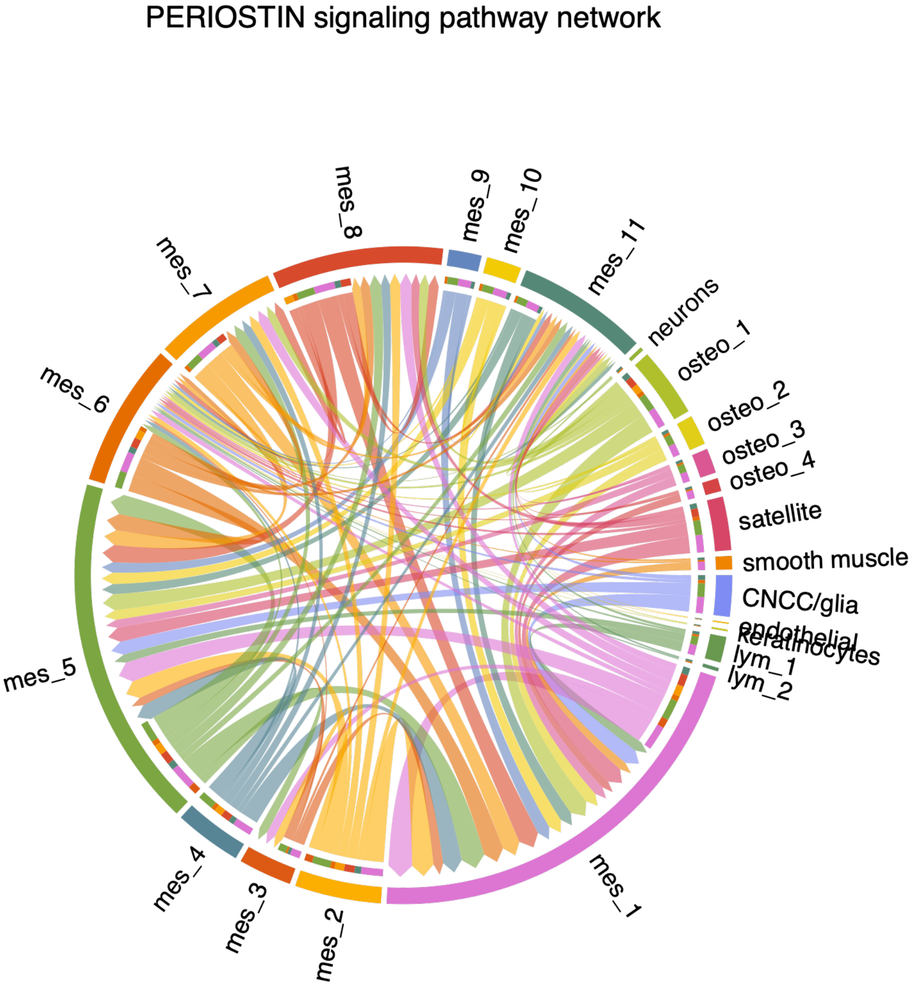


Figure 10 – Network diagrams showing ligand-receptor expression in the PERIOSTIN signaling pathway. Ligands expressed by a cluster are marked with boxes colored by the corresponding target cluster. Receptors expression is denoted with pointed lines in the color of the source ligand. Abbreviations: CNCC = cranial neural crest cells, endothelial = vascular endothelial, lym = lymphatic endothelium, mes = mesenchymal, osteo = osteogenic.

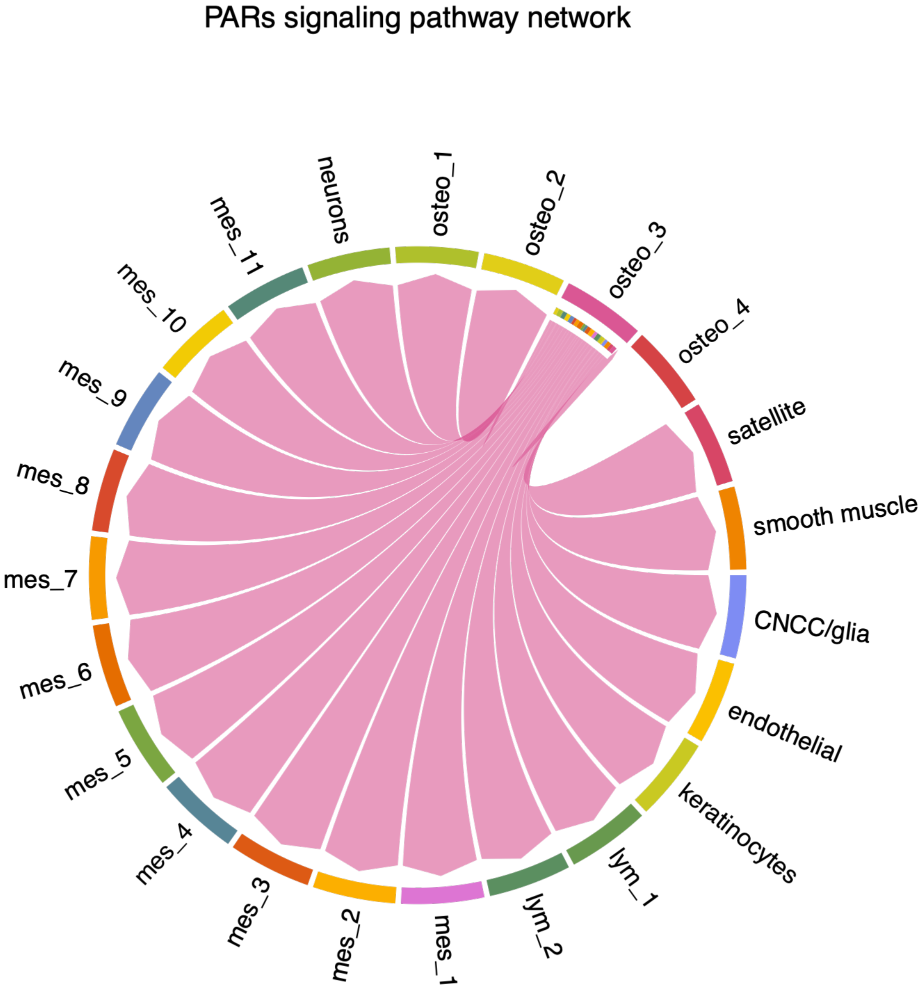


Figure 11 – Network diagrams showing ligand-receptor expression in the PARs signaling pathway. Ligands expressed by a cluster are marked with boxes colored by the corresponding target cluster. Receptors expression is denoted with pointed lines in the color of the source ligand. Abbreviations: CNCC = cranial neural crest cells, endothelial = vascular endothelial, lym = lymphatic endothelium, mes = mesenchymal, osteo = osteogenic.

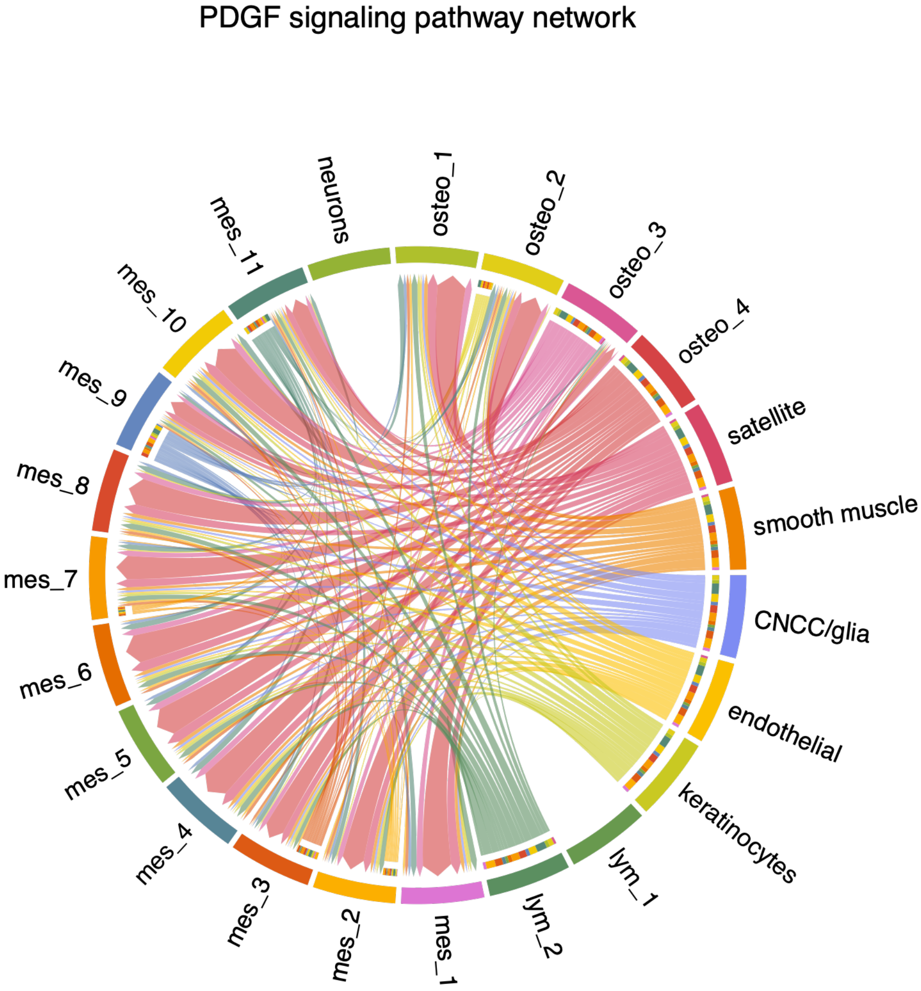


Figure 12 – Network diagrams showing ligand-receptor expression in the PDGF signaling pathway. Ligands expressed by a cluster are marked with boxes colored by the corresponding target cluster. Receptors expression is denoted with pointed lines in the color of the source ligand. Abbreviations: CNCC = cranial neural crest cells, endothelial = vascular endothelial, lym = lymphatic endothelium, mes = mesenchymal, osteo = osteogenic.

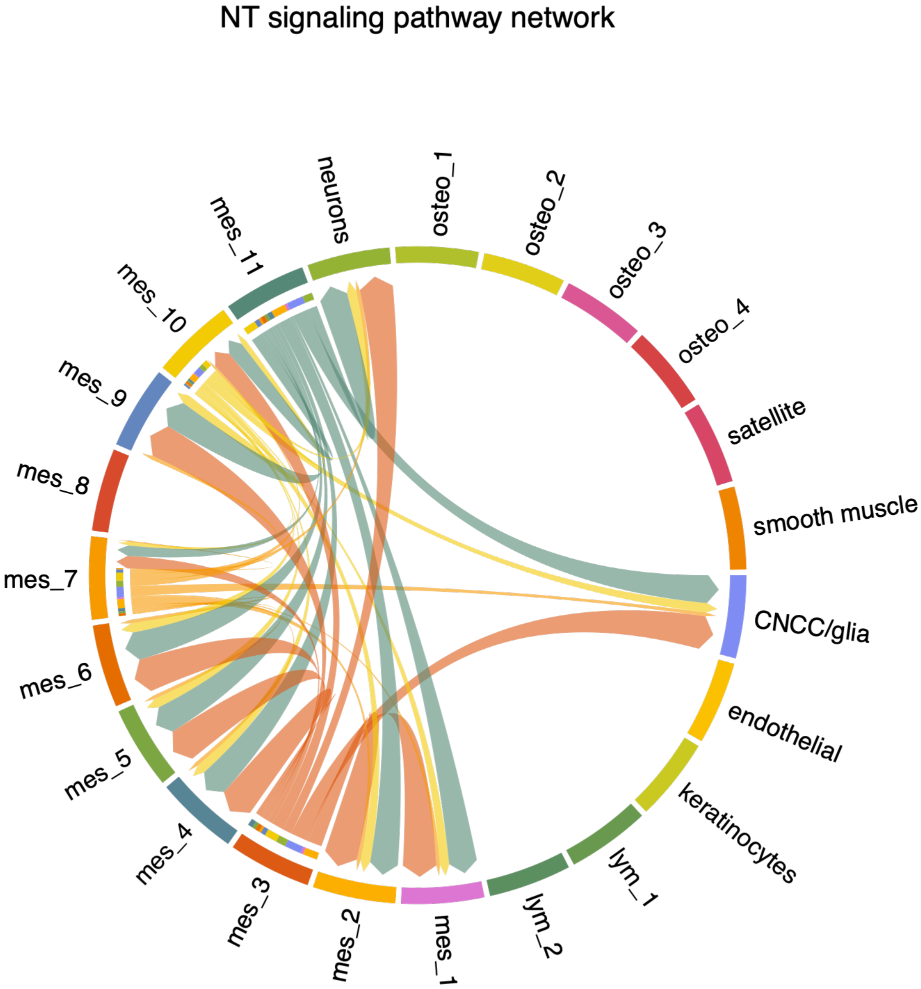


Figure 13 – Network diagrams showing ligand-receptor expression in the NT signaling pathway. Ligands expressed by a cluster are marked with boxes colored by the corresponding target cluster. Receptors expression is denoted with pointed lines in the color of the source ligand. Abbreviations: CNCC = cranial neural crest cells, endothelial = vascular endothelial, lym = lymphatic endothelium, mes = mesenchymal, osteo = osteogenic.

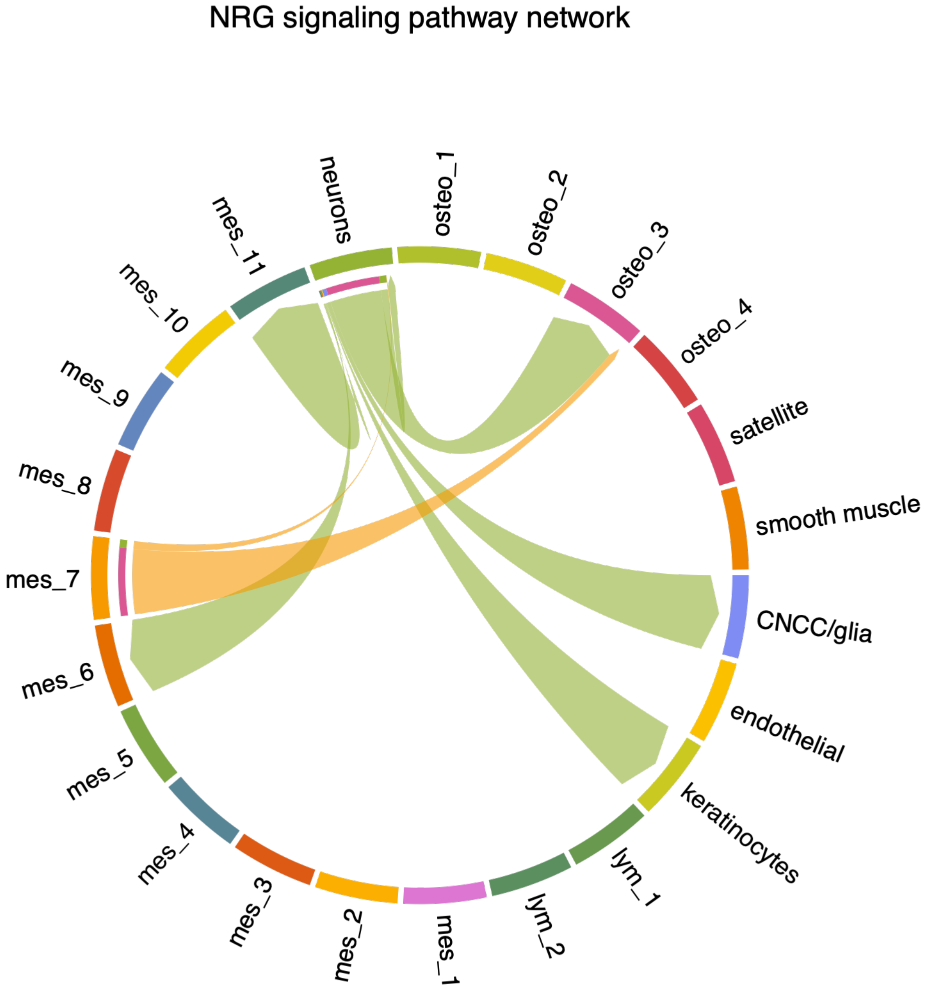


Figure 14 – Network diagrams showing ligand-receptor expression in the NRG signaling pathway. Ligands expressed by a cluster are marked with boxes colored by the corresponding target cluster. Receptors expression is denoted with pointed lines in the color of the source ligand. Abbreviations: CNCC = cranial neural crest cells, endothelial = vascular endothelial, lym = lymphatic endothelium, mes = mesenchymal, osteo = osteogenic.

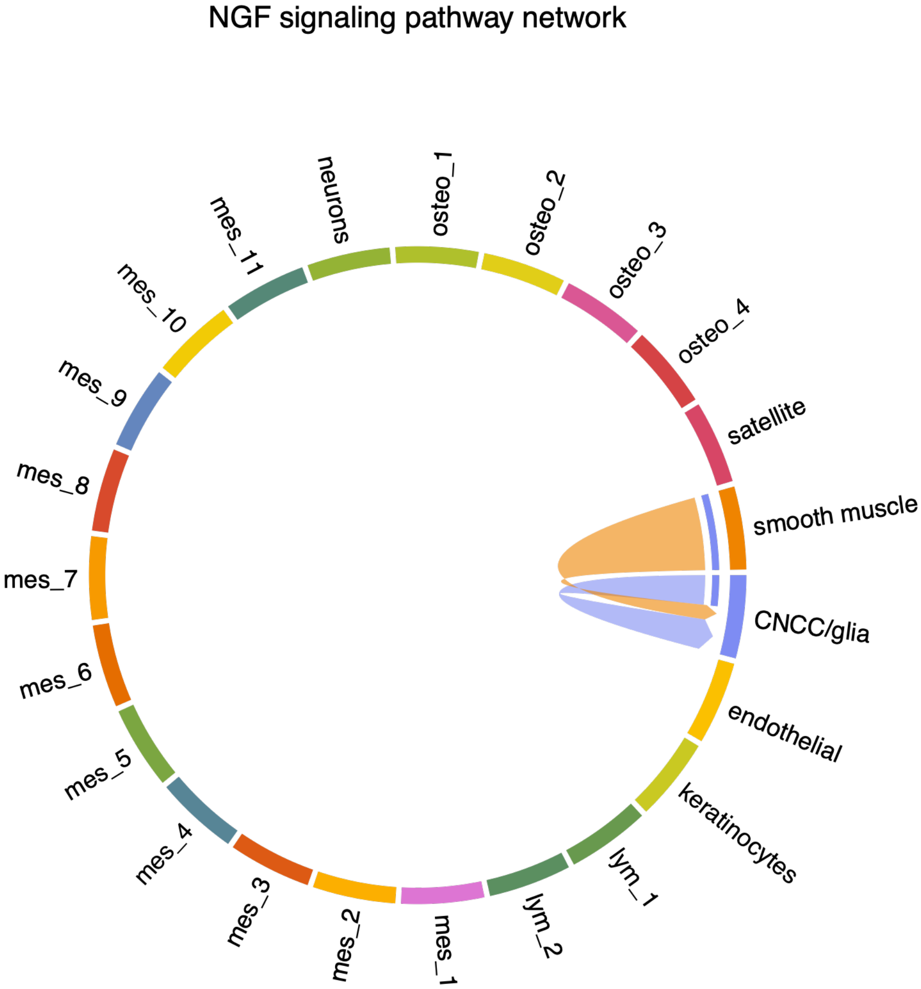


Figure 15 – Network diagrams showing ligand-receptor expression in the NGF signaling pathway. Ligands expressed by a cluster are marked with boxes colored by the corresponding target cluster. Receptors expression is denoted with pointed lines in the color of the source ligand. Abbreviations: CNCC = cranial neural crest cells, endothelial = vascular endothelial, lym = lymphatic endothelium, mes = mesenchymal, osteo = osteogenic.

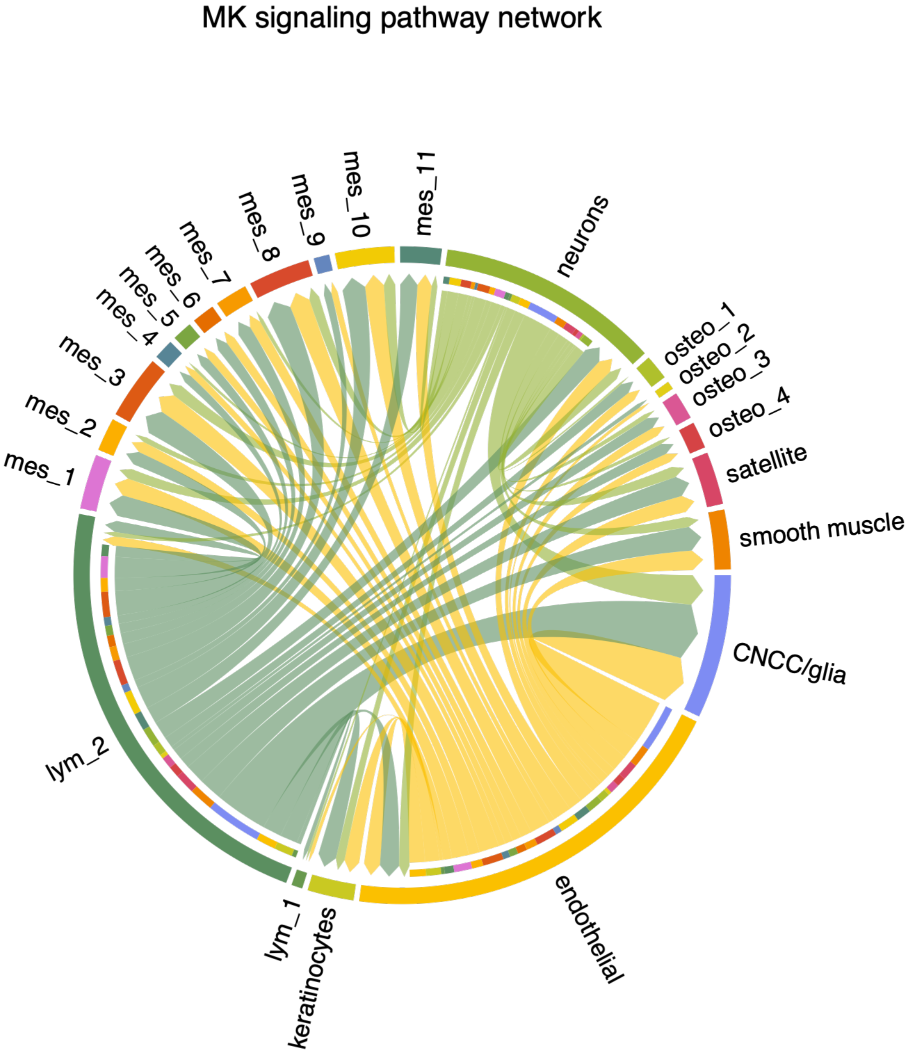


Figure 16 – Network diagrams showing ligand-receptor expression in the MK signaling pathway. Ligands expressed by a cluster are marked with boxes colored by the corresponding target cluster. Receptors expression is denoted with pointed lines in the color of the source ligand. Abbreviations: CNCC = cranial neural crest cells, endothelial = vascular endothelial, lym = lymphatic endothelium, mes = mesenchymal, osteo = osteogenic.

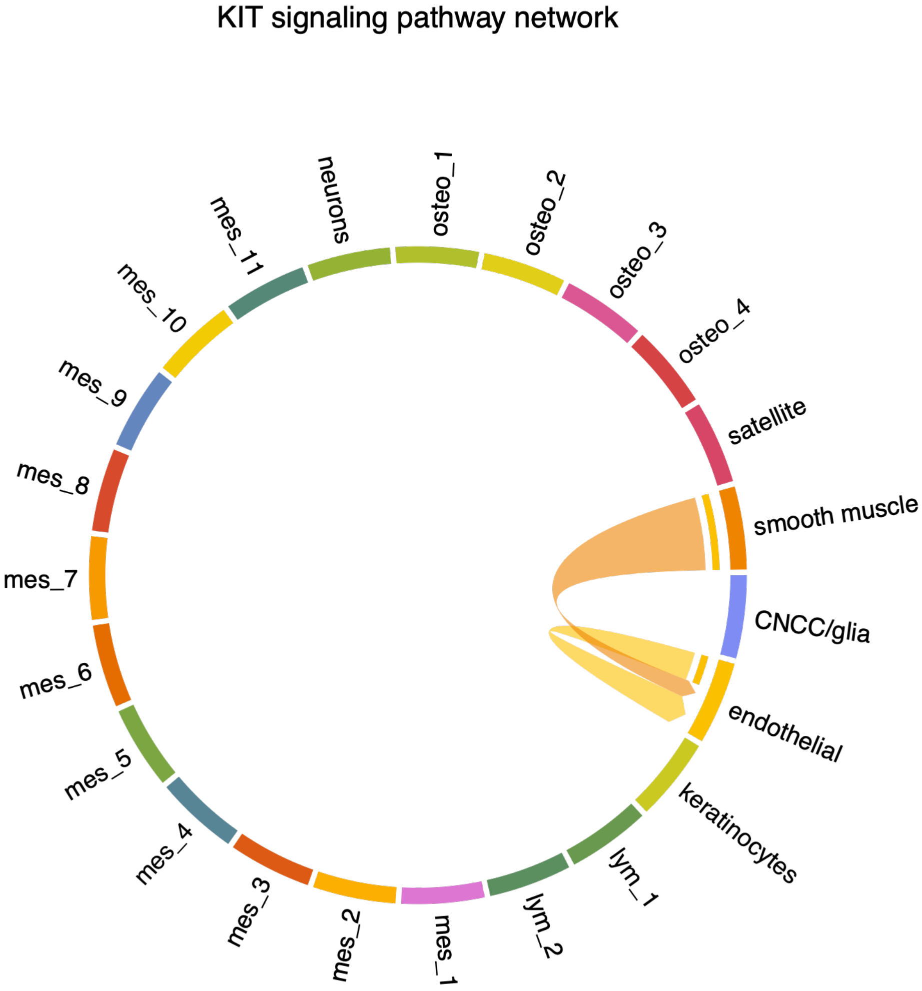


Figure 17 – Network diagrams showing ligand-receptor expression in the KIT signaling pathway. Ligands expressed by a cluster are marked with boxes colored by the corresponding target cluster. Receptors expression is denoted with pointed lines in the color of the source ligand. Abbreviations: CNCC = cranial neural crest cells, endothelial = vascular endothelial, lym = lymphatic endothelium, mes = mesenchymal, osteo = osteogenic.

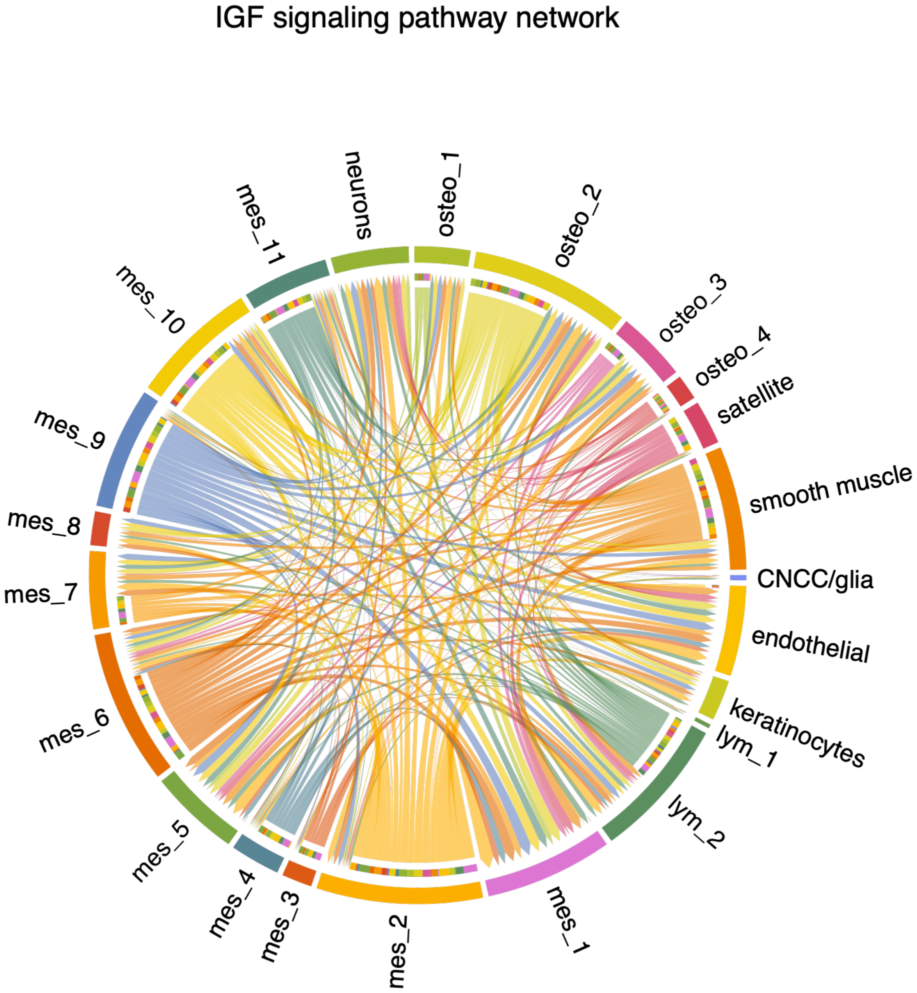


Figure 18 – Network diagrams showing ligand-receptor expression in the IGF signaling pathway. Ligands expressed by a cluster are marked with boxes colored by the corresponding target cluster. Receptors expression is denoted with pointed lines in the color of the source ligand. Abbreviations: CNCC = cranial neural crest cells, endothelial = vascular endothelial, lym = lymphatic endothelium, mes = mesenchymal, osteo = osteogenic.

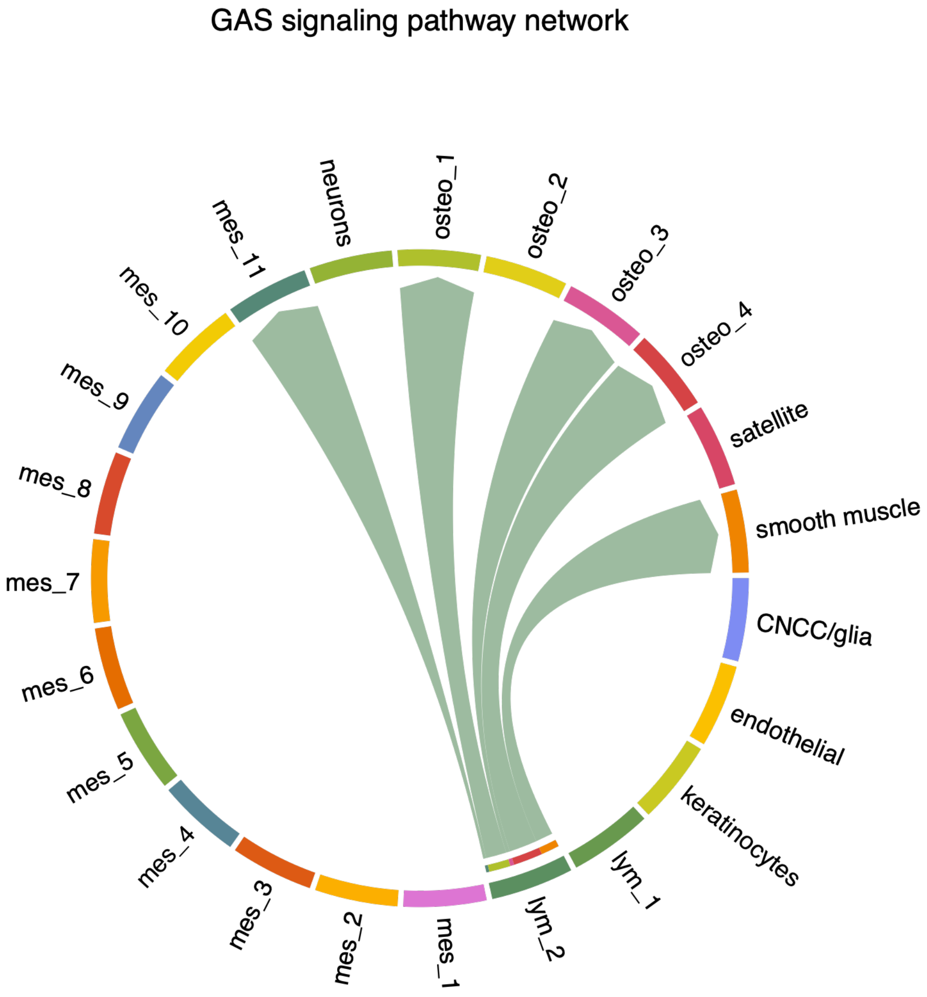



Figure 19 – Network diagrams showing ligand-receptor expression in the GAS signaling pathway. Ligands expressed by a cluster are marked with boxes colored by the corresponding target cluster. Receptors expression is denoted with pointed lines in the color of the source ligand. Abbreviations: CNCC = cranial neural crest cells, endothelial = vascular endothelial, lym = lymphatic endothelium, mes = mesenchymal, osteo = osteogenic.

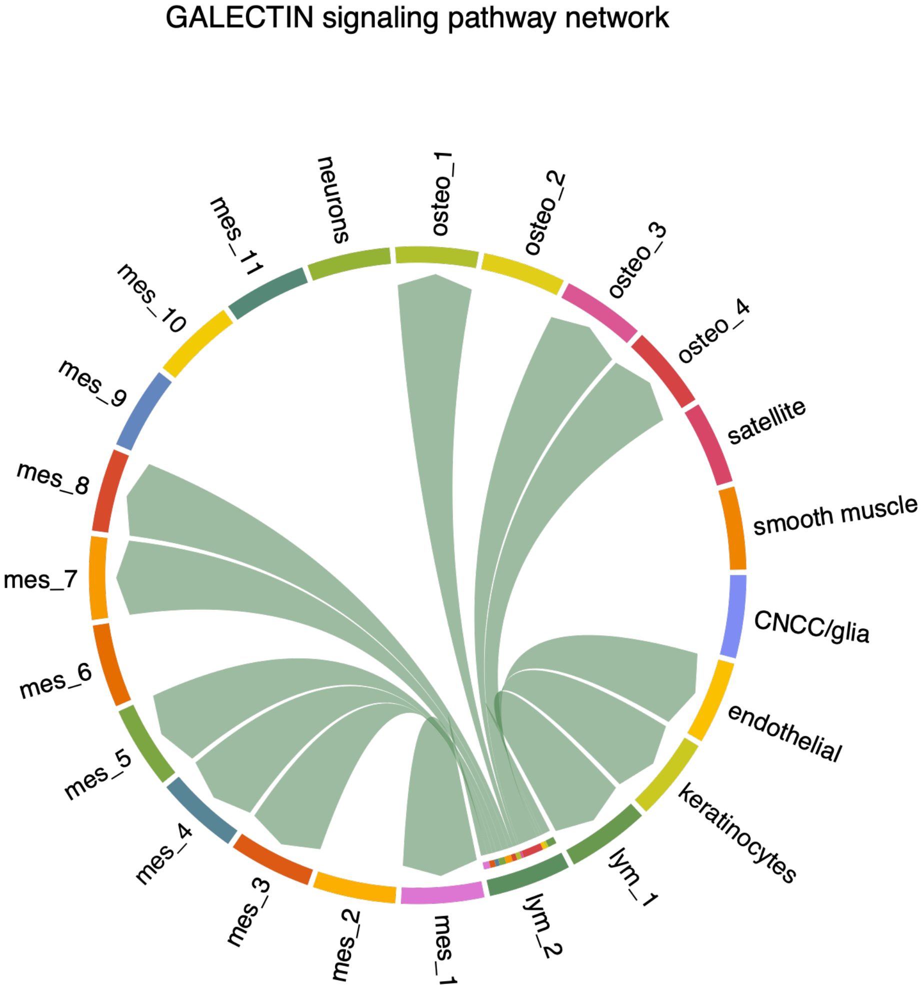


Figure 20 – Network diagrams showing ligand-receptor expression in the GALECTIN signaling pathway. Ligands expressed by a cluster are marked with boxes colored by the corresponding target cluster. Receptors expression is denoted with pointed lines in the color of the source ligand. Abbreviations: CNCC = cranial neural crest cells, endothelial = vascular endothelial, lym = lymphatic endothelium, mes = mesenchymal, osteo = osteogenic.

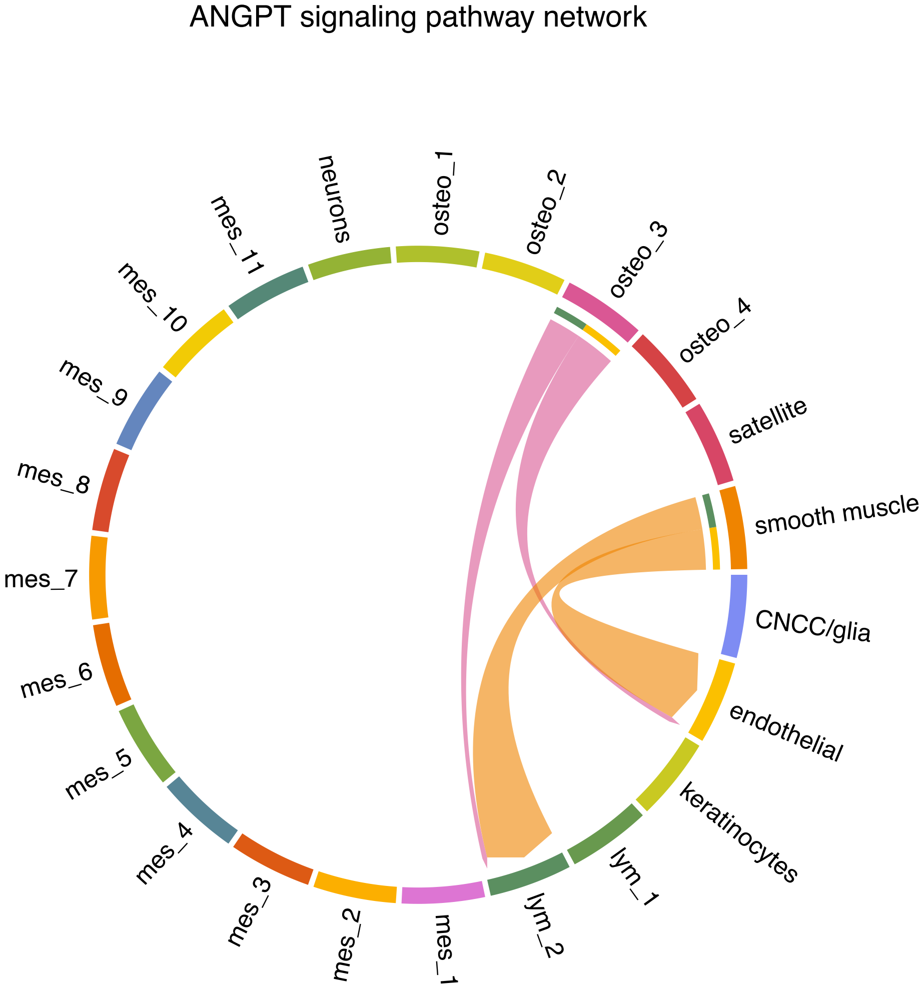


Figure 21 – Network diagrams showing ligand-receptor expression in the ANGPT signaling pathway. Ligands expressed by a cluster are marked with boxes colored by the corresponding target cluster. Receptors expression is denoted with pointed lines in the color of the source ligand. Abbreviations: CNCC = cranial neural crest cells, endothelial = vascular endothelial, lym = lymphatic endothelium, mes = mesenchymal, osteo = osteogenic.

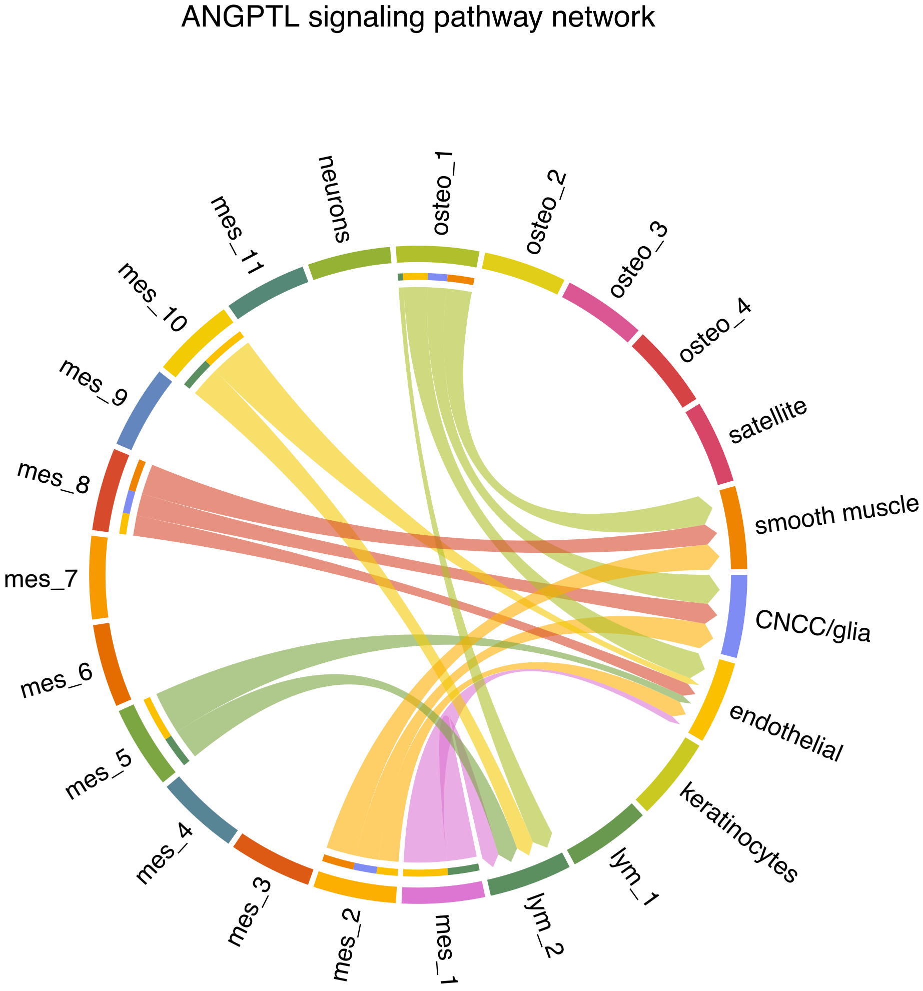



Figure 22 – Network diagrams showing ligand-receptor expression in the ANGPTL signaling pathway. Ligands expressed by a cluster are marked with boxes colored by the corresponding target cluster. Receptors expression is denoted with pointed lines in the color of the source ligand. Abbreviations: CNCC = cranial neural crest cells, endothelial = vascular endothelial, lym = lymphatic endothelium, mes = mesenchymal, osteo = osteogenic.

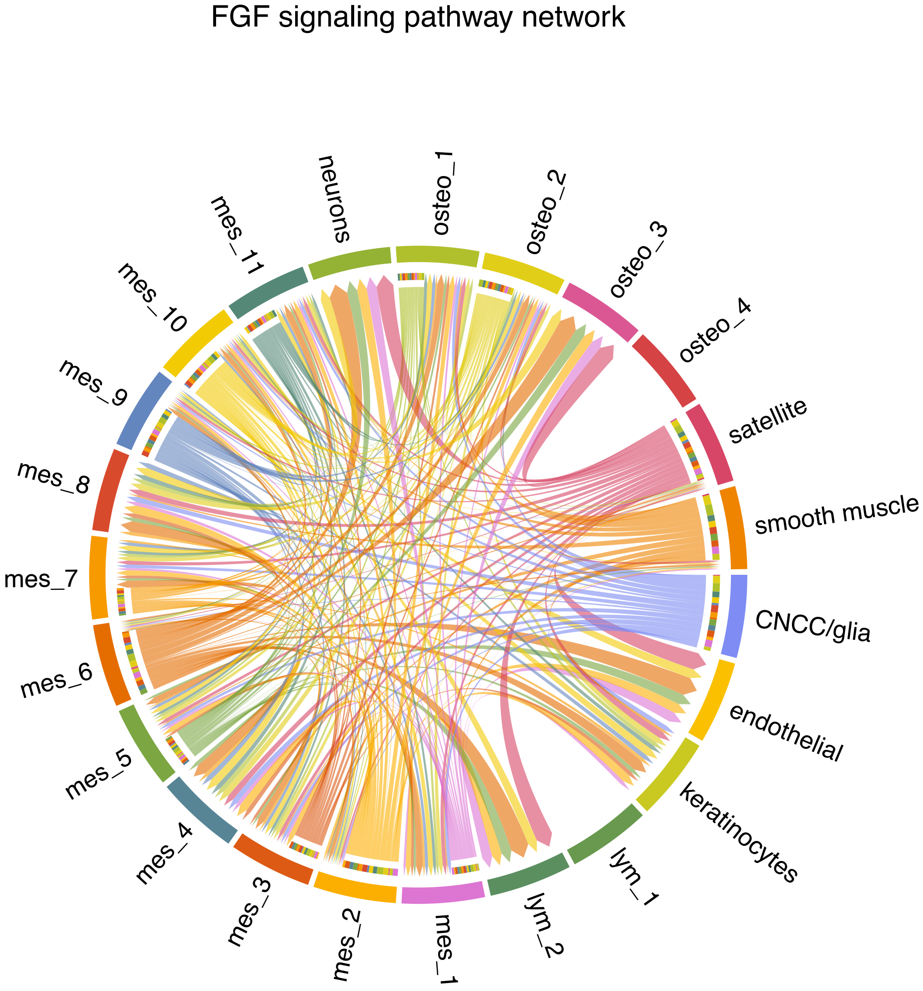


Figure 23 – Network diagrams showing ligand-receptor expression in the FGF signaling pathway. Ligands expressed by a cluster are marked with boxes colored by the corresponding target cluster. Receptors expression is denoted with pointed lines in the color of the source ligand. Abbreviations: CNCC = cranial neural crest cells, endothelial = vascular endothelial, lym = lymphatic endothelium, mes = mesenchymal, osteo = osteogenic.
